# ARID1A loss reshapes nucleosome occupancy to redistribute TOP2A and modulate etoposide sensitivity

**DOI:** 10.64898/2026.12.06.771686

**Authors:** Eetu A Holtta, Alison Harrod, Karen A Lane, Bryan J Venters, Connor P Frasier, James T Anderson, Alison Ribeiro, Zuzanna Kozik, Jyoti S Choudhary, Manuel Stucki, Michael-Christopher Keogh, Alan Lau, Jessica A Downs

## Abstract

ARID1A, a subunit of the BAF chromatin remodelling complex, is the most frequently mutated SWI/SNF subunit in cancer, yet how its loss alters the response to topoisomerase II (TOP2) poisons remains unclear. Using isogenic cell line models, we show that ARID1A loss increases sensitivity to the TOP2 poison etoposide in most contexts, and this sensitivity correlates with changes in chromatin-bound TOP2A. Mapping TOP2A in an isogenic RPE1 model reveals that ARID1A loss causes a global redistribution of TOP2A, yet neither ARID1A-dependent gene expression changes nor ARID1A binding sites account for most sites of TOP2A redistribution. Instead, single-molecule Fiber-seq shows that ARID1A loss increases nucleosome occupancy at discrete genomic regions that coincide with sites of altered TOP2A and cohesin (RAD21) binding, a pattern consistent with a failure of ARID1A-dependent histone octamer eviction. An unbiased analysis identifies ARID1A-bound sites and sites of TOP2A or RAD21 loss among the features most strongly associated with increased nucleosome occupancy. Together, these findings indicate that ARID1A loss remodels the topological landscape of chromatin through regional nucleosome gain and cohesin redistribution, repositioning TOP2A and altering the cellular response to TOP2 poisons.

## INTRODUCTION

Topoisomerase IIa (TOP2A) relieves supercoiling generated during transcription and replication and resolves DNA catenanes^1^. Its chromatin association is therefore influenced by patterns of gene expression as well as by the topological chromatin landscape. Topoisomerase II poisons such as etoposide (ETP) stabilise TOP2 cleavage complexes and prevent re-ligation, leading to DNA breaks^2^. The abundance of TOP2A on chromatin correlates well with ETP sensitivity^3–5^, and TOP2-dependent breaks are influenced by cohesin-mediated architecture and gene expression^6,7^. In addition, reduced linker histone supply alters chromatin structure and increases the demand for TOP2 binding, modifying cellular tolerance to TOP2 poisons^8^. These observations identify the chromatin landscape as a determinant of the TOP2 poison response, but how specific remodelling defects shape this response remains unclear.

Mammalian SWI/SNF complexes comprise three assemblies; canonical BAF (hereafter referred to as BAF), polybromo-associated BAF (PBAF), and non-canonical BAF (ncBAF). These are defined by subunit compositions and distinct genomic localisation patterns. BAF, characterised by the presence of ARID1A or its paralogue ARID1B, preferentially occupies distal enhancers^9,10^. ARID1A loss disrupts BAF targeting, while PBAF localisation remains largely unaffected^11^. Beyond gene regulation, SWI/SNF has been implicated in organising chromatin compartments^12,13^ and a connection between SWI/SNF activity and cohesin association with chromatin has been uncovered^14–19^.

Several studies have reported functional interactions between BAF and TOP2A^20–23^. ARID1A was reported to recruit TOP2A to chromatin^20^, and consistent with this, ARID1A loss is associated with resistance to TOP2 poisons^24^. However, ARID1A loss has also been found to sensitise cells to ETP^25,26^, raising the possibility that ARID1A influences TOP2 activity through additional mechanisms. How ARID1A loss produces different cellular responses to TOP2 poisons in different cellular models, and what mechanisms influence these outcomes, remains unresolved.

ARID1A is the most frequently mutated SWI/SNF subunit in cancer, with loss of function mutations frequently found in clear cell ovarian carcinoma and colorectal cancer^27,28^. Here, using a panel of engineered cell line models with ARID1A deficiency, including non-cancerous, ovarian cancer, and colorectal cancer backgrounds, we find that ARID1A loss most often increases ETP sensitivity, which correlates with changes in the TOP2A chromatin bound population. Moreover, we find that ARID1A loss leads to genome-wide TOP2A redistribution, and neither ARID1A binding sites nor changes in gene expression can entirely account for this redistribution. Instead, single molecule Fiber-seq analysis reveals focal increases in nucleosome occupancy at sites of altered cohesin binding in ARID1A-deficient cells, suggesting that the topological state of the cells, and thus the capacity of chromatin to absorb superhelical stress, is perturbed. Together, these data indicate that ARID1A maintains a nucleosome landscape that helps to define both cohesin and TOP2A distribution patterns, consequently influencing the cellular response to TOP2 poisons.

## RESULTS

### ARID1A loss alters chromatin-bound TOP2A and modulates etoposide sensitivity

To better understand the relationship between ARID1A and TOP2A, we tested the sensitivity of a panel of ARID1A proficient and deficient isogenic cell lines to ETP. The cell line models included immortalised non-cancer cells and cancer-derived cells in settings with frequent ARID1A loss, such as colon and ovarian cancers (Fig. 1a and Supplementary Fig. 1a,b;^29,30^).

**Fig. 1:**
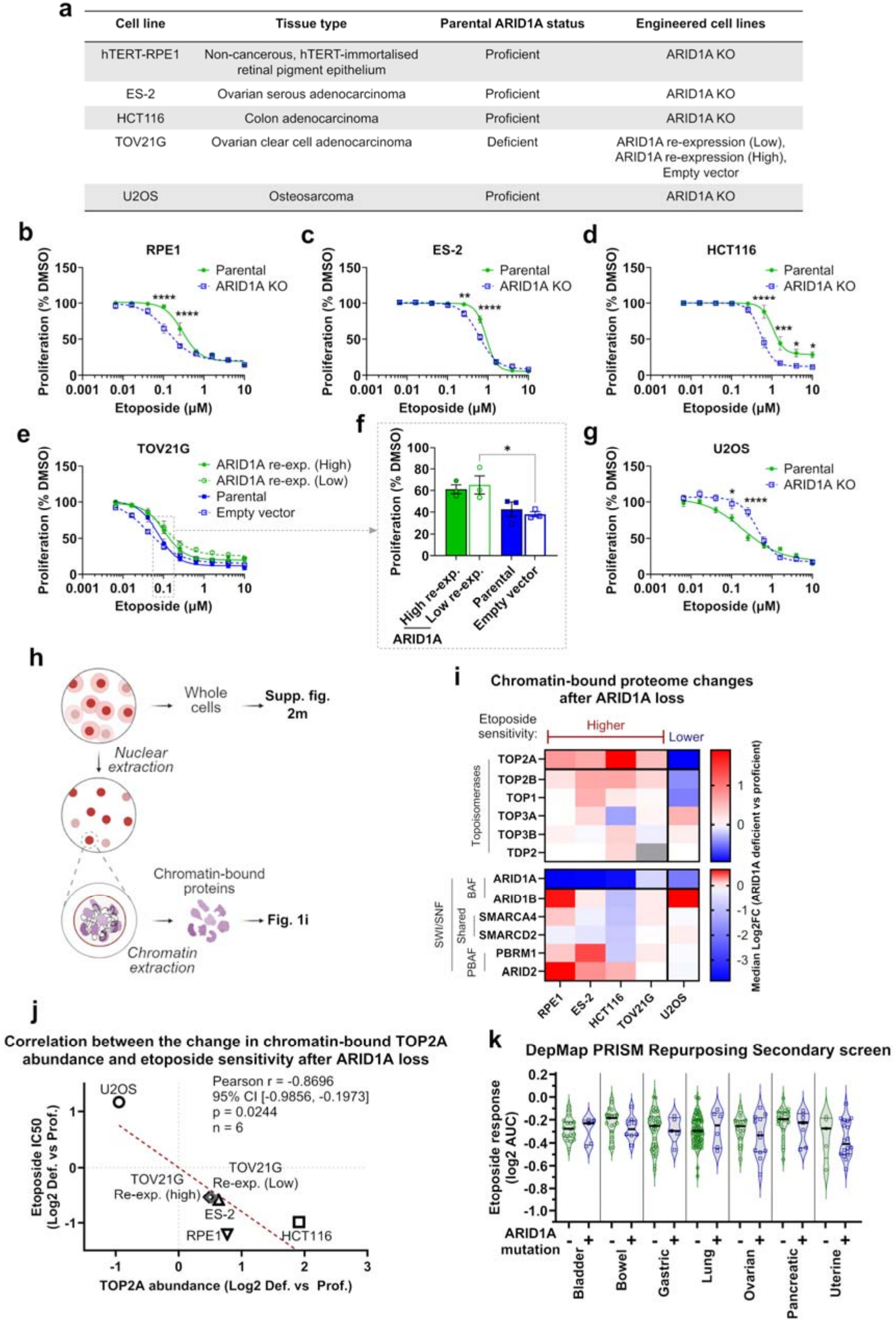
ARID1A loss can increase the sensitivity of cells to TOP2A-trapping drug etoposide and increase chromatin-bound protein levels of TOP2A. **a** Description of the isogenic ARID1A proficient and deficient cell line pairs used in this study. **b–g** Proliferation of ARID1A proficient and deficient cell lines measured using sulforhodamine B (SRB) assay with continuous exposure to etoposide for 120h. Proliferation was measured as a % of DMSO-treated cells and fitted with 4-parameter non-linear regression model in RPE1 (n = 3) (b), ES-2 (n = 4) (c), HCT116 (n = 3) (d), TOV21G (n = 3) (e–f), U2OS (n = 4) (g) cell lines, showing mean ± SEM. Data were analysed with 2-way ANOVA with Šídák’s multiple comparisons test where *p < 0.05, **p < 0.01, ***p < 0.001 and ****p < 0.0001.**h** Schematic illustrating the proteomic analyses (total protein and chromatin-bound) shown in Fig. 1i and Supp. Fig. 2m. **i** Median log2 fold-change (Log2FC) of protein abundance in the chromatin-bound fraction in ARID1A deficient versus proficient cells detected using LC-MS, with the effect of ARID1A loss on etoposide sensitivity highlighted above. Grey colour indicates the protein was not detected. TOV21G parental cell abundances are compared to ARID1A re-expressing clones. RPE1, ES-2, HCT116 and U2OS are n = 3, TOV21G are n = 4. **j** Pearson correlation between median Log2FC of chromatin-bound TOP2A (i) and etoposide Log2 IC50 from (b–g). **k** Sensitivity of cancer cell lines with WT ARID1A (-) or ARID1A damaging mutations (+) to etoposide shown as Log2 area under the curve (AUC) from 8-point concentration-response curve after 120h treatment. Each point represents an individual cell line in cancers with n ≥ 4 cell lines. Differences were non-significant based on unpaired two-tailed Welch’s t-test. Data generated by^32^ and accessed from DepMap Portal (<u>https://depmap.org/</u>).

Compared to ARID1A-proficient cells, the ARID1A-deficient clones from RPE1, ES-2, HCT116 and TOV21G cell lines were modestly but reproducibly more sensitive to ETP (Fig. 1b-f and Supplementary Fig. 1c,e). In contrast, loss of ARID1A in the U2OS cell line resulted in ETP resistance (Fig. 1g and Supplementary Figure 1d,e).

One potential explanation for the differential ETP sensitivity is that ARID1A loss leads to changes in chromatin-bound TOP2 levels in a cell line specific manner. To investigate this possibility, we analysed the chromatin-bound proteomes (chromatomes) of these cell lines using liquid chromatography-tandem mass spectrometry (LC-MS/MS) (Fig. 1h). Analysis of these data show that the ARID1A-deficient clones in RPE1, ES-2, HCT116 and TOV21G cell lines have more TOP2A on chromatin relative to the isogenic ARID1A-proficient cells (Fig. 1i). The chromatin-bound abundance of TOP2B, which can also be trapped by etoposide, followed the same pattern as TOP2A, but the magnitude of change was lower. TOP1, TOP3A and TOP3B or the phosphodiesterase TDP2, which resolves trapped TOP2, were less consistently influenced by ARID1A in these cell lines (Fig. 1i). In contrast, ARID1A loss in U2OS cells leads to decreased TOP2A, TOP2B, and TOP1 chromatin association (Fig. 1i).

We also performed chromatin fractionation and analysed TOP2A by Western blotting in the RPE1 and U2OS cell line models. The ARID1A KO in U2OS cells had lower TOP2A on chromatin when compared with the parental U2OS cells (Supplementary Figure 2a-c), consistent with the proteomic data (Fig. 1i). When the same analyses were performed in the RPE1 cell line model, no robust differences were apparent (Supplementary Figure 2d-f). However, ARID1A loss results in mild cell cycle profile changes in RPE1 cells (Supplementary Fig. 2g,h), which could mask an effect since TOP2A levels can be regulated in a cell cycle-dependent manner ^31^. We therefore arrested the cells in G1 or G2 and performed the same analysis. We find clear increases in TOP2A on chromatin in G1, but not G2, phase cells when ARID1A is deficient (Supplementary Fig. 2i-l).

We analysed the total proteomes of each cell line to determine whether the change in chromatin association was driven by changes in protein expression levels. However, while differences were apparent, they did not correlate with the TOP2 levels in the chromatin-bound fractions (Supplementary Fig. 2m), suggesting changes in chromatin bound levels are not driven by protein expression levels. Indeed, in some lines, such as RPE1, the loss of ARID1A leads to a lower overall level of TOP2A, yet more is present in the chromatin fraction.

When the sensitivity to ETP was compared with the chromatin-bound TOP2A abundance for each cell line model, we find a robust correlation (Fig. 1j). Together, these data suggest that ARID1A influences TOP2A chromatin association and this impacts on the response to ETP.

We further examined the response of a wider range of cell lines to ETP using data from^32^ by plotting their response to ETP in cell lines stratified by ARID1A mutational status. In ovarian and uterine cancer lines, ARID1A mutant cells show greater sensitivity to ETP than cell lines without ARID1A mutation (Fig. 1k), but this is not significant, and there is a broad range of responses apparent, consistent with cell line context modifying the effect. Together with reports identifying ARID1A loss as a factor that leads to either ETP sensitivity or resistance^24–26^, these data raise the possibility that ARID1A loss can variably influence ETP sensitivity depending on topological requirements for chromatin-bound TOP2A.

### TOP2A is globally redistributed in ARID1A-deficient RPE1 cells

To understand how ARID1A might impact on TOP2 chromatin binding, we performed CUT&RUN mapping (Fig. 2a). We focused on TOP2A, since this showed the greatest differences in the chromatin-bound proteome, and we used the non-cancer derived RPE1 cell line model. We found that conditions adapted from CC-seq^33^, in which cells are exposed to a short pulse of a high ETP dose combined with the proteasomal inhibitor MG132 to stabilise TOP2A on chromatin, gave reproducible results across multiple replicates (Fig. 2b, Supplementary Fig. 3).

**Fig. 2:**
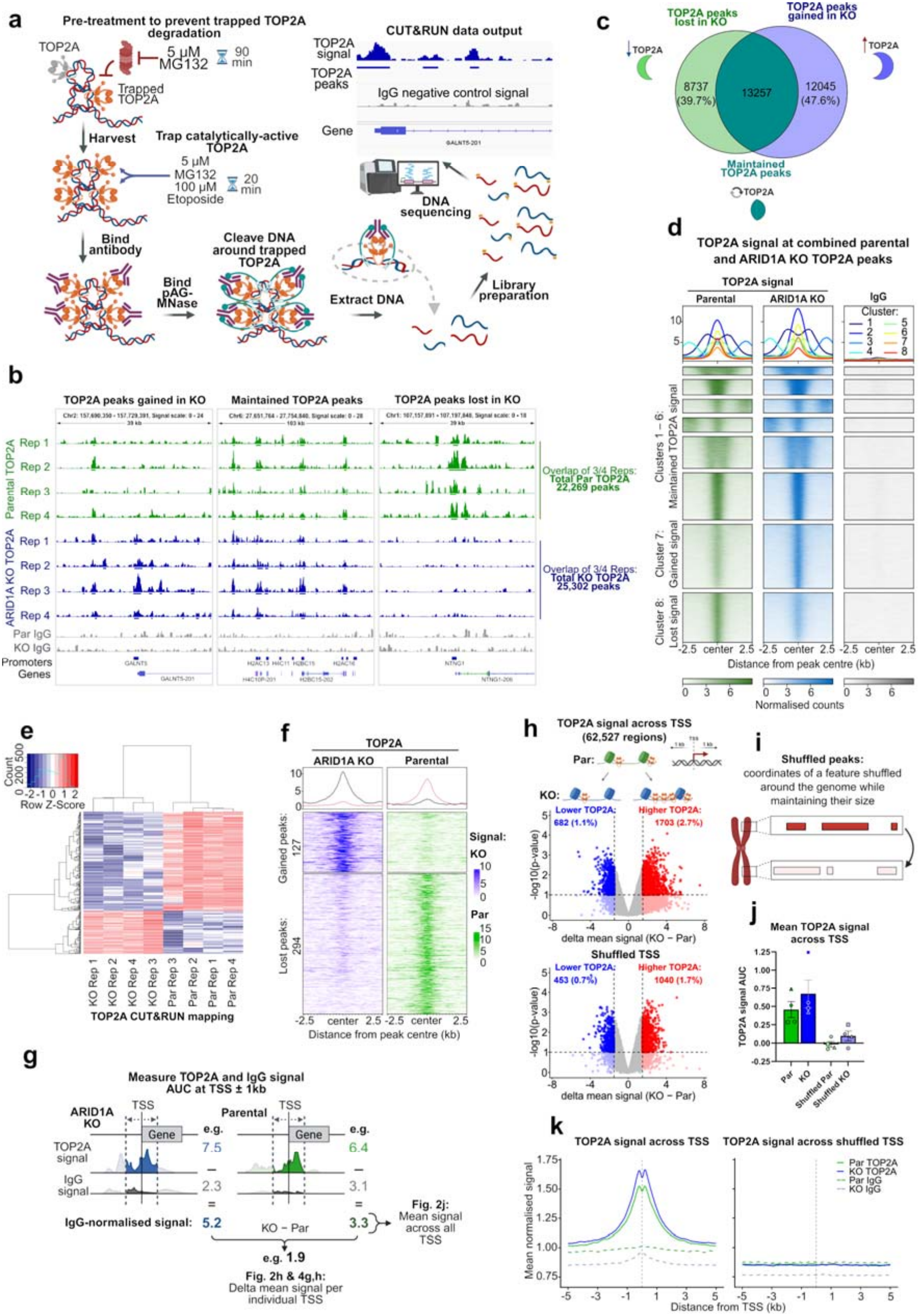
ARID1A loss causes a genome-wide redistribution of chromatin-bound TOP2A. **a** Workflow for genome-wide mapping of etoposide-trapped catalytically active TOP2A in RPE1 parental and ARID1A KO cell lines using CUT&RUN. **b** Representative genome tracks showing the read coverage for TOP2A CUT&RUN mapping in RPE1 parental (green) and ARID1A KO (blue) cells with corresponding significant (TOP2A versus IgG control) peaks underneath. The number of peaks found in at least 3 out of 4 replicates are shown on the right. **c** Venn diagram showing the overlap of consensus (found in 3 of 4 replicates) TOP2A peaks from parental RPE1 or ARID1A KO cells, where the non-overlapping peaks represent the TOP2A peaks that were either lost (green) or gained (blue) after ARID1A loss, respectively, while the overlapping peaks are maintained TOP2A peaks (cyan). **d** Heatmap showing the mean RPE1 parental TOP2A (green), ARID1A KO TOP2A (blue) and IgG control (grey) CUT&RUN signal within ±2.5 kb the centre of combined parental and ARID1A KO TOP2A peaks. The average signal plot is shown on top. **e**,**f** Analysis of the differential TOP2A binding pattern between RPE1 parental and ARID1A KO samples using DiffBind R package. **e** Heatmap showing row-scaled normalised read counts at FDR < 0.25, where red, blue and white indicate signal above, below or not different to the row mean, respectively. Unsupervised hierarchical clustering of the columns and rows are shown. **f** Heatmap of gained and lost TOP2A binding sites in RPE1 ARID1A KO (blue) versus parental (green) samples at FDR < 0.25, with average signal plot shown above. **g** Schematic of area under the curve (AUC) analysis of TOP2A signal within 1kb of transcription start sites (TSS). **h** Volcano plots showing the TOP2A signal AUC normalised to IgG control within 1kb of TSS, showing delta mean and -log10 of p-value (-log10(*p*-value) of TOP2A signal in ARID1A KO versus parental RPE1 cells. Significantly altered sites (delta mean < -1.5 or > 1.5, p-value < 0.1) are coloured in blue for lower and red for higher TOP2A binding, with number of sites shown on top. **i** Schematic showing how the shuffled controls were generated.**j** Bar chart showing the averaged TOP2A signal from the four replicates. Differences are not significant (2-way ANOVA with Šídák’s multiple comparisons test). **k** Signal plots of mean TOP2A and IgG signal centred ± 2.5 kb of TSS sites (left), and shuffled TSS sites (right).

Using a consensus set of peaks present in at least 3 of 4 TOP2A mapping replicates, we compared the patterns of TOP2A in parental RPE1 and ARID1A KO cells. This identified more regions with TOP2A binding in ARID1A KO cells compared with parental (Fig. 2c). and included both gained and lost binding sites (Fig. 2b-d), suggesting that TOP2A is not only increased on chromatin, but also globally redistributed.

We also analysed the peaks using DiffBind, where samples clustered according to genotype (Fig. 2e), indicating reproducible TOP2A redistribution in the ARID1A KO cells. Unexpectedly, this analysis found fewer peaks gained in the KO cells in this analysis (Fig. 2f). However, the intensity of peaks gained in the knockout is greater than peaks gained in parental cells (Fig. 2f), consistent with more TOP2A trapped on chromatin in the ARID1A KO.

To explore this further, we performed an area under the curve (AUC) analysis of TOP2A signal compared with the IgG control signal across 2 kb regions, using transcription start sites (TSS) to centre the analysis (Fig. 2g). This approach identified a proportion of sites with higher TOP2A signal in ARID1A KO cells when compared with parental RPE1 cells (Fig. 2h), which is greater than expected by chance when using shuffled coordinates (Fig. 2h,i). There is also a small number of sites with lower TOP2A signal at these locations than expected by chance (Fig. 2h,i), consistent with redistribution. Finally, looking at the mean TOP2A signal per replicate (Fig. 2j) or the aggregate mean TOP2A signal (Fig. 2k) centred on TSSs, we find a trend towards greater signal in the ARID1A KO compared with the parental cells (Fig. 2j,k), suggesting an overall increase in chromatin-bound TOP2A in ARID1A KO cells. It is important to note that the mapping data identifies trapped, and thus catalytically active TOP2A, which could represent a subset of chromatin-bound TOP2A. When taken together with the proteomic analysis of chromatin-bound TOP2A, these data suggest that in RPE1 cells, ARID1A loss leads to both an overall increase and a redistribution of TOP2A on chromatin.

### TOP2A redistribution is independent of ARID1A occupancy

ARID1A was reported to interact directly with TOP2A and bring it to chromatin^20^. One possibility, therefore, is that loss of ARID1A-dependent recruitment of TOP2A in the ARID1A KO cells allows a population of TOP2A to redistribute to other genomic locations. To test this, we mapped ARID1A in our RPE1 cell line using CUT&RUN and found that 33.8% of TOP2A peaks overlap with ARID1A binding sites (Figure 3a-c), consistent with BAF being important for a subset of TOP2A chromatin association. However, when we compared the changes in TOP2A distribution in the KO cells to the pattern of ARID1A occupancy, we find that the relationship is not straightforward. TOP2A is lost from a subset of ARID1A-bound sites in the KO cells but maintained at other ARID1A-bound sites (Fig. 3a), suggesting that factors other than ARID1A are important for recruiting or maintaining TOP2A at these locations.

**Fig. 3:**
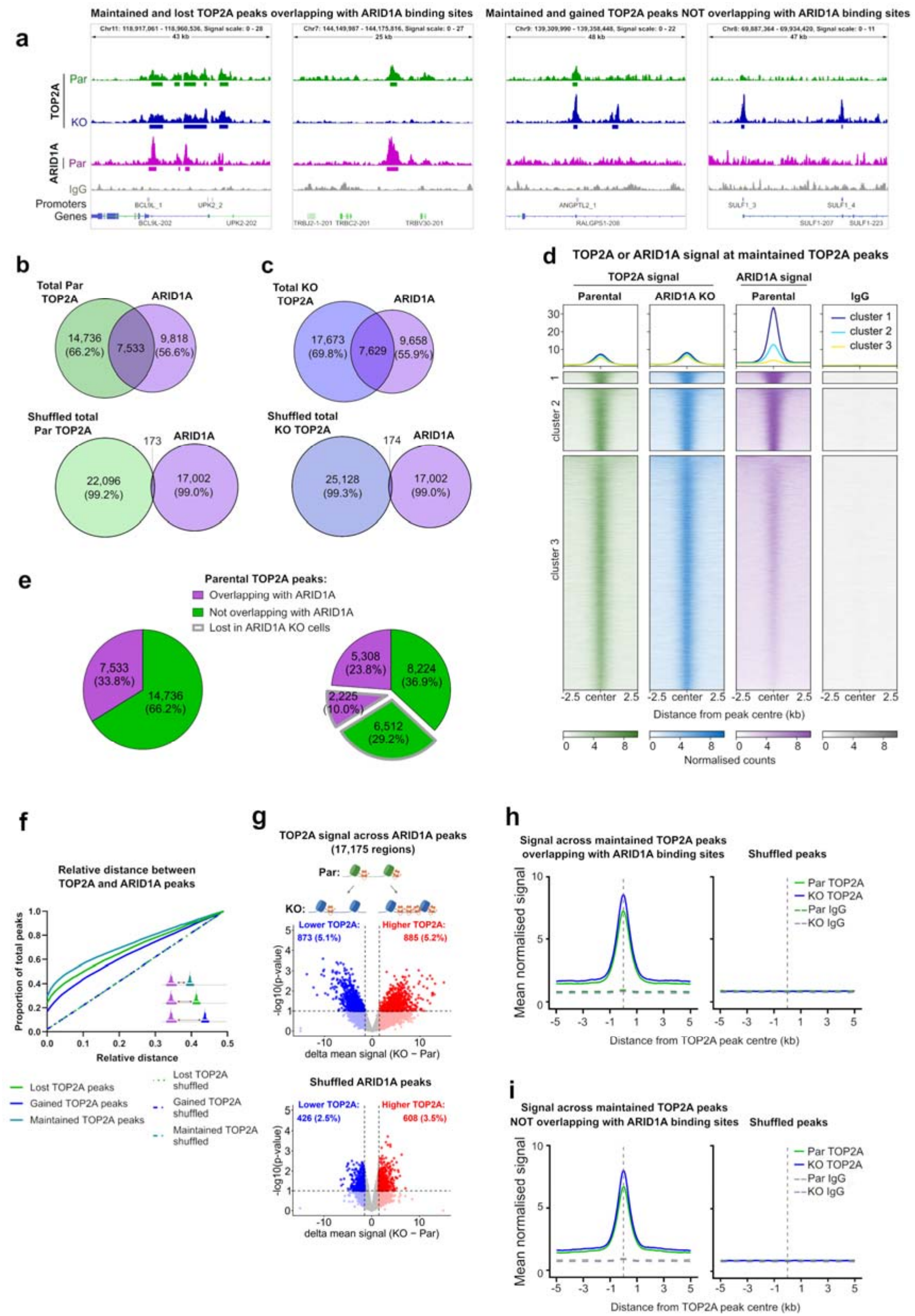
Chromatin redistribution of TOP2A is independent of ARID1A. **a** Representative genome tracks showing the mean CUT&RUN signal for parental TOP2A (green) (*n* = 4), ARID1A KO TOP2A (blue) (*n* = 4), parental ARID1A (purple) (*n* = 3) and parental IgG control (grey) (*n* = 3). **b**, **c** Venn diagrams showing the overlap between ARID1A consensus peaks (peaks found in at least 2 out of 3 replicates) and total parental TOP2A peaks (b) or total ARID1A KO TOP2A peaks (c), with the respective overlaps with shuffled TOP2A peaks shown underneath. **d** Heatmap showing the mean parental TOP2A, ARID1A KO TOP2A, parental ARID1A and IgG control signal at the maintained TOP2A peaks shared between parental and ARID1A KO samples, with signal plot shown on top. **e** Pie charts showing the fraction of parental TOP2A peaks either overlapping or not overlapping with ARID1A (left), with those that are lost in ARID1A KO cells shown as an exploding slice (right). **f** Plot showing the cumulative fraction of relative distance between the consensus ARID1A peaks and lost, gained or maintained TOP2A peaks, or the respective shuffled peaks. The peaks are co-localised at relative distance of 0.0. **g** Volcano plots showing the TOP2A signal area under the curve (AUC), normalised to IgG control at ARID1A binding sites, showing delta mean and -log10 of p-value (-log10(*p*-value) of TOP2A signal in ARID1A KO versus parental RPE1 cells. Significantly altered sites (delta mean < -1.5 or > 1.5, p-value < 0.1) are coloured in blue for lower and red for higher TOP2A binding, with number of sites shown on top. TOP2A at shuffled ARID1A peaks is shown below. **h**, **i** Signal plots showing the mean parental TOP2A or ARID1A KO TOP2A signal, and respective IgG signal within 2.5 kb from maintained TOP2A peaks that overlap with ARID1A peaks (h) or that do not overlap with ARID1A peaks (i). The signal at respective shuffled peaks is shown on the right.

Moreover, when the TOP2A peaks that are maintained in both cell lines are examined, the strength of binding is not related to ARID1A presence (Fig. 3d). When we look at the TOP2A sites that are lost in the ARID1A KO cells, a similar proportion were lost from sites where ARID1A was stably bound and from sites where ARID1A was not stably bound (Fig. 3e). We further interrogated the relative distance between TOP2A and ARID1A peaks and found that the TOP2A peaks closest to ARID1A bound locations are those that are maintained in the ARID1A KO cells (Fig. 3f).

When we measured the AUC of TOP2A signal at ARID1A peaks, we found that ARID1A loss leads to a shift in TOP2A signal at around 10% of these sites (Fig. 3g), but this is apparent in both directions – higher as well as lower, and more than expected by chance. When we analyse aggregate signal, TOP2A signal in the KO cells is similarly higher at sites where ARID1A is bound (Fig. 3h) and at sites where ARID1A is not bound (Fig. 3i), suggesting that the loss of TOP2A signal is influenced by features other than ARID1A. These data therefore suggest that, while ARID1A might recruit or stabilise TOP2A at a subset of genomic locations, TOP2A redistribution in the absence of ARID1A is being influenced by additional factors.

### Gene expression and sequence features explain a minority of TOP2A redistribution

To understand what other factors might drive TOP2A redistribution, we first investigated the potential relationship with changes in gene expression. In addition to decatenation, TOP2A functions at promoters and has regulatory roles in transcription at gene promoters^34,35^. Furthermore, we observed a small increase in the proportion of TOP2A at TSSs (Fig. 2h,k) and at promoters in the ARID1A KO cells (Fig. 4a,b). Therefore, one possibility is that TOP2A is released from genes whose expression is decreased in the ARID1A KO cells and mobilised to genes with increased expression in a manner driven by changes in RNA pol II-generated torsional stress.

**Fig. 4:**
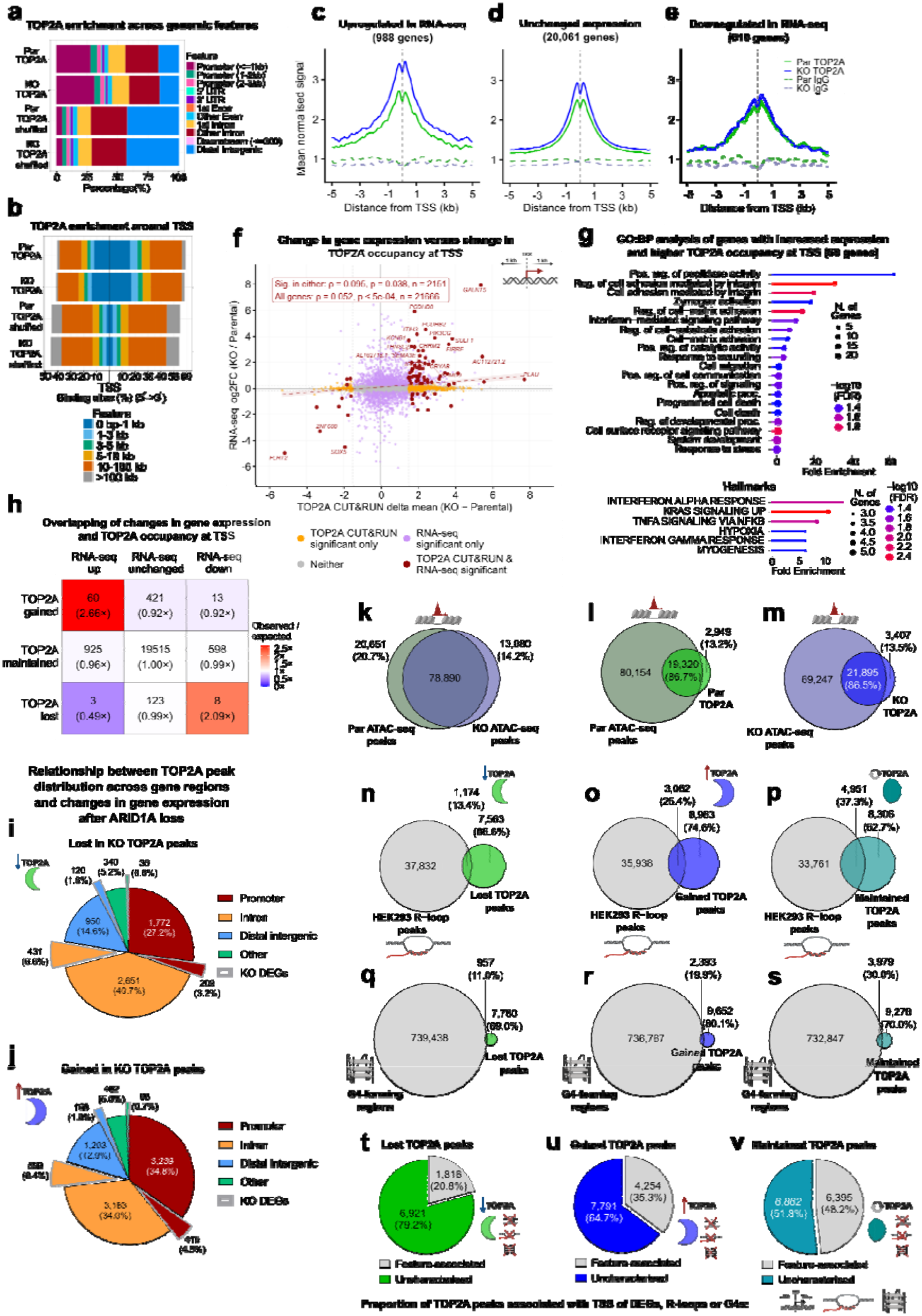
Gene expression and secondary structure forming regions only account for a minority of TOP2A changes after ARID1A loss. **a**, **b** Stacked colour bar chart showing the genomic distribution of TOP2A peaks across genomic features (a) or around at transcription start sites (TSS) (b). **c**–**e** Signal plots showing the mean parental and ARID1A KO TOP2A and IgG control signal within 2.5 kb of TSS of genes whose expression are upregulated (*p*-adj < 0.05 & log2FC > 0.2) (c), unchanged (*p*-adj > 0.05 or |log2FC| < 0.2) (d), downregulated (*p*-adj < 0.05 & log2FC < -0.2), or (e) in RNA-seq data from ARID1A KO versus parental cells. **f** Scatterplot showing the log2 fold-change (FC) of RNA-seq mRNA abundance against delta mean TOP2A CUT&RUN signal area under the curve (AUC) in ARID1A KO versus parental cells within 1 kb of transcription start sites. The orange, pink and red dots depict genes that are significantly changed in TOP2A CUT&RUN only, RNA-seq only or in both datasets, respectively. The vertical and horizontal dashed grey lines show the significance cutoffs for TOP2A CUT&RUN (*p* < 0.05 & |Log2FC (ARID1A KO vs Parental)| > 1.5) and RNA-seq (*p*-adj < 0.05 & |Log2FC (ARID1A KO vs Parental)| > 0.2), respectively. The dashed red line shows the regression line for the genes that were significant in either dataset, with 95% CI, and the red box shows the Spearman correlation coefficient, *p*-value and number of genes. TOP2A CUT&RUN data are *n* = 4 and RNA-seq are *n* = 3 for parental and *n* = 4 for ARID1A KO. **g** Gene ontology: biological processes (GO:BP) or Hallmarks pathway analysis of genes with both significantly higher TOP2A binding at TSS and higher expression after ARID1A loss. **h** Contingency table showing the number of genes in each data set and, in brackets, the ratio of observed to expected counts. Independence of the classifications was tested with chi-squared test (χ² = 72.8, df = 4, p = 5.9 × 10□¹□) and the direction of change in both assays was tested using Fisher’s exact test (odds ratio = 11.8, p = 0.0005), where 68 out of 84 genes changed in the same direction. **i**, **j** Pie charts showing the distribution of lost (i) and gained (j) TOP2A peaks across genomic features, with the grey-outlined slices showing the fraction at genes whose expression was changed after ARID1A loss. **k** Overlap of ATAC-seq peaks from RPE1 parental and ARID1A KO cells (consensus peaks found in 2/3 replicates). **l**, **m** Overlap of total parental (l) or ARID1A KO TOP2A (m) peaks with ATAC-seq peaks from the same genotype. **n** – **p** Overlap of lost (n), gained (o) or maintained (p) TOP2A peaks with R-loops mapped using MapR in HEK293. **q** – **s** Overlap of lost (q), gained (r) or maintained (s) TOP2A peaks with predicted G4-forming sequences from Quadron. **t** – **v** Pie charts showing the fraction of “feature-associated” TOP2A peaks that overlap with transcription start sites (TSS) of differentially-expressed genes (DEG), R-loops or G4s or uncharacterised peaks that are not associated with these features for TOP2A binding that was lost (t), gained (u) or maintained (v) after ARID1A loss.

To test this, we compared RNA-seq data generated from the RPE1 and ARID1A KO cells with the TOP2A binding data. First, we binned genes according to their ARID1A-dependent expression changes and plotted TOP2A signal across the transcription start sites (TSS). As expected, the aggregate TOP2A signal was higher in the ARID1A KO cells at sites with increased gene expression (Fig. 4c), consistent with a role in driving TOP2A redistribution. However, the signal was also higher at genes whose expression was unchanged (Fig. 4d) and maintained at genes whose expression was decreased (Fig. 4e). Looking at individual genes, we found that there is a small subset where changes in expression correlated with changes in TOP2A binding in the ARID1A KO (Fig. 4f-h). This was most apparent in genes whose expression was upregulated (Fig. 4g,h), and pathway analysis shows enrichment of cell adhesion and extracellular matrix related pathways, although the number of genes within each pathway is low (Fig. 4g). Conversely, downregulated genes collectively showed very little decrease in TOP2A binding in the ARID1A KO cells (Fig. 4h). Notably, the majority of sites where TOP2A is gained or lost in the KO cells do not overlap with genes whose expression changes significantly in the absence of ARID1A (Fig. 4f,h). Quantifying these data, we find that differentially expressed genes make up a minority of sites with TOP2A changes in distribution in the ARID1A KO cells (Fig. 4i,j). Performing these analyses using TOP2A occupancy across gene bodies rather than at TSS showed an even weaker pattern (Supplementary Fig. 4a-d). These data suggest the majority of TOP2A localisation changes in the ARID1A KO cells are not driven by transcriptional activity.

We additionally investigated the possibility that the altered TOP2A binding sites in the ARID1A KO cells shared other defining features. We first used ATAC-seq data generated from the RPE1 and ARID1A KO cells (Fig. 4k) to look at the relationship between changes in TOP2A binding and regions of open chromatin. As expected, the majority of TOP2A binding sites in the parental RPE1 cells are in regions of open chromatin and this relationship is maintained in the ARID1A KO cells (Fig. 4l,m and Supplementary Fig. 4e,f). Next, we intersected the TOP2A consensus peaks with other genomic features, such as R loops and G quadruplex (G4) structures (Figure 4n-s and Supplementary Fig. 4g,h), as well as repetitive sequences and histone tail post-translational modifications (PTMs) (Supplementary Fig. 4i). In most cases, TOP2A binding to repetitive sequences or regions with histone PTMs was similar in the parental RPE1 and ARID1A KO cells (Supplementary Fig. 4i), apart from R loops and G quadruplexes, where TOP2A signal is modestly higher at a subset of sites in the ARID1A KO cells (Fig. 4n-s, and Supplementary Fig. 4g-i). Yet, even when combined with differentially expressed genes, these features do not account for the majority of TOP2A changes in the ARID1A KO cells (Fig. 4t-v), indicating that other factors are driving its redistribution.

### ARID1A loss increases nucleosome occupancy at discrete sites

G4s and R-loops are influenced by DNA supercoiling and topology. Therefore, these data are consistent with the possibility that changes in global chromatin topology exist in the ARID1A-deficient cells and these drive the redistribution of TOP2A. Recently, linker histone biogenesis was identified as a factor influencing ETP tolerance^8^, with lower linker histone levels creating altered chromatin organisation, thus leading to increased demand for TOP2 chromatin binding. We therefore interrogated our chromatin bound proteomic dataset for differences in histone protein levels. Strikingly, the levels of chromatin-bound core histones and linker histones were mainly increased in the ETP-sensitive ARID1A deficient cell lines that have increased chromatin bound TOP2A (Fig. 5a). In contrast, in U2OS cells, where TOP2A on chromatin is lower and cells are resistant to ETP when ARID1A is deficient, there are reduced levels of core histones and linker histones in the chromatin (Fig. 5a). Notably, these patterns are not apparent when total protein levels were analysed (Supplementary Fig. 5a), nor when histone gene expression levels are compared in the RPE1 and TOV21G cell line models where RNA-seq data is available (Supplementary Fig. 5b), suggesting that the ARID1A-dependent impact on histone incorporation in chromatin is not driven by altered protein expression levels. These data nevertheless suggest that there could be a difference in nucleosome occupancy in ARID1A deficient cells that influences TOP2A binding patterns.

**Fig. 5:**
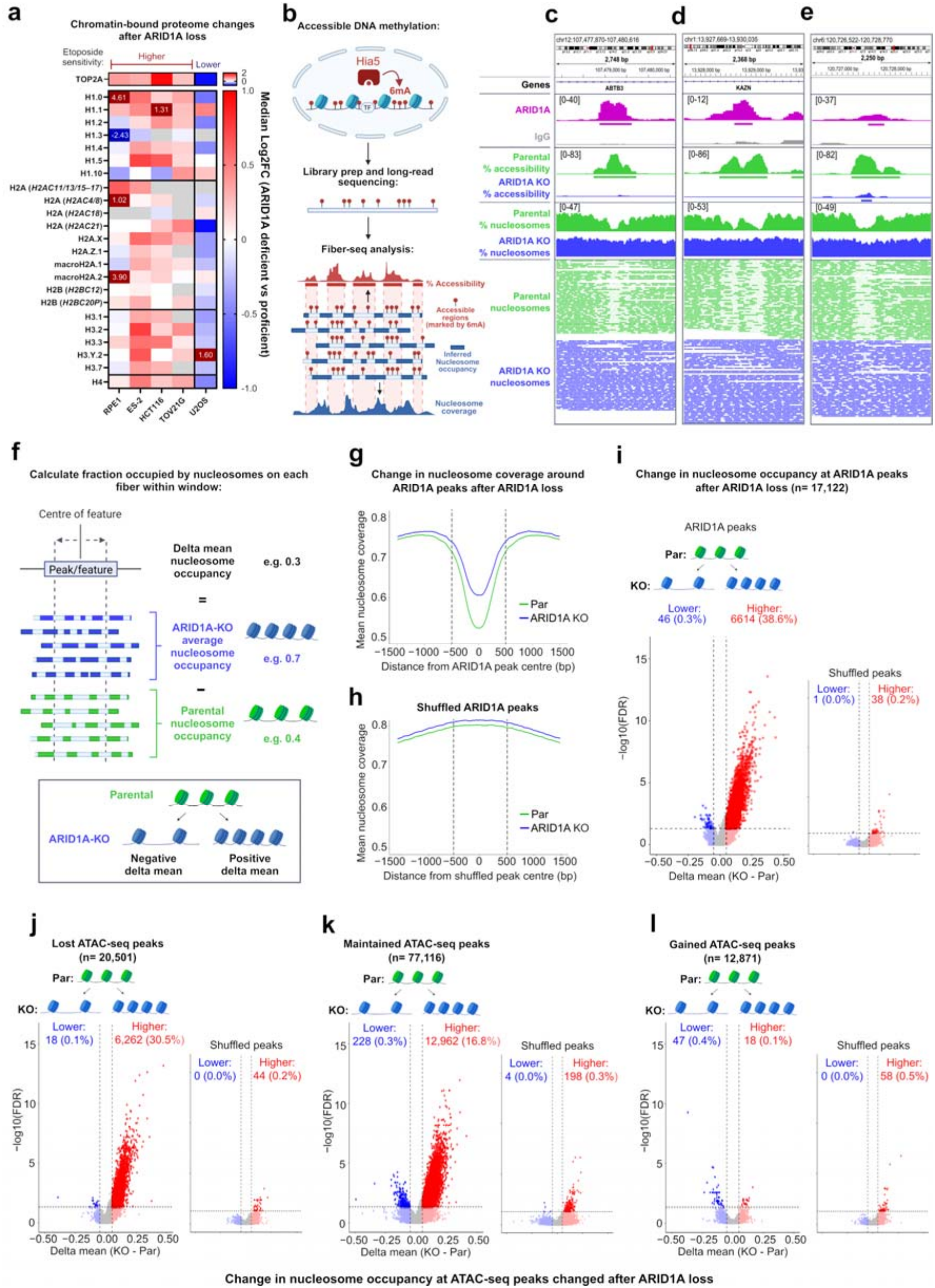
ARID1A loss can alter histone incorporation globally and nucleosome occupancy at specific sites. **a** Median log2 fold-change (Log2FC) of histone protein abundance in the chromatin-bound fraction in ARID1A deficient versus proficient cells, with the effect of ARID1A loss on etoposide sensitivity highlighted above. Grey colour indicates the protein was not detected. TOV21G parental cell abundances are compared to ARID1A re-expressing clones. RPE1, ES-2, HCT116 and U2OS are *n* = 3, TOV21G are *n* = 4. When the Log2FC value of a cell was outside the defined range of -1 to 1, the cells are darker and the value is shown. **b** Schematic of Fiber-seq analysis. Hia5 generates N□-methyladenine (6mA) marks on accessible regions of the genome, depicted as red lollipops, which are used to infer nucleosome occupancy, shown as blue bars. **c** – **e** Representative genome tracks showing individual nucleosome fibers from RPE1 parental (green) and ARID1A KO (blue) cells and the calculated % accessibility and % nucleosome coverage. ARID1A (purple) and IgG (grey) were mapped using CUT&RUN in RPE1 parental cells. **f** Schematic showing how change in nucleosome occupancy (delta mean) after ARID1A loss is calculated around genomic features. **g**, **h** Signal plots showing how the mean nucleosome occupancy from Fiber-seq differs between RPE1 parental and ARID1A KO cells within +/- 1.5 kb of the centre of ARID1A peaks (g) or shuffled ARID1A peaks (h). **i** – **l** Volcano plots showing delta mean versus -log10 of false discovery rate (-log10(*FDR*) of nucleosome occupancy in ARID1A KO versus parental RPE1 cells +/- 500 bp of ARID1A peaks (i) or lost (j), maintained (k) or gained (l) ATAC-seq peaks. Significantly altered sites (delta mean < -0.05 or > 0.05, FDR < 0.1) are coloured in blue for lower and red for higher nucleosome occupancy, with number of sites shown on top. The corresponding signal at shuffled peaks are shown next to their respective plots, where the axis scales are identical to the parent plot.

To examine this in more detail, we performed Fiber-seq^36–38^ on parental RPE1 and ARID1A KO cells. This assay combines use of Hia5 methyltransferase-mediated 6-methylAdenine (6mA) DNA footprinting with long-read sequencing to provide a readout of chromatin accessibility at single molecule resolution (Fig. 5b). We first established that the total number of reads, 6mA levels, average nucleosome lengths, and autocorrelation plots showed similar profiles between the two cell lines (Supplementary Fig. 5c-f), allowing us to compare their chromatin occupancy. Interestingly, we noticed that a subset of genomic locations showed increased nucleosome occupancy in the ARID1A KO cells (Fig. 5c-e), consistent with the proteomic data. Importantly, this was apparent at specific locations rather than uniformly distributed across the genome (Fig. 5c-e, Supplementary Fig. 5g,h).

To quantify this, we centred the analysis on specific features, calculated the nucleosome-occupied fraction on each fiber within a defined window, then plotted the difference (delta mean) between average occupancy in ARID1A KO versus parental cells for each site (Fig. 5f). The first feature we tested was ARID1A-bound sites, where we might anticipate a change in nucleosome occupancy. Indeed, we found that nucleosome occupancy is higher at ARID1A binding sites in the ARID1A KO cells (Fig. 5g), and this difference is largely absent when a control using shuffled coordinates is performed (Fig. 5h). These data are consistent with a recent report that ARID1A is required by BAF to transfer histone octamers^39^, suggesting that loss of ARID1A would lead to increased nucleosome density at these locations.

In this analysis, the difference was most substantial in the 500 bp flanking the ARID1A peak center (Fig. 5g), suggesting its impact on nucleosome density is confined to a relatively limited region. Using this smaller window of 1 kb centred on the ARID1A peak, we interrogated the data by plotting the delta mean at each individual location and found loss of ARID1A led to increased nucleosome occupancy at 38.6% of sites normally bound by ARID1A in parental cells (Fig. 5i), which is over 190-fold higher than expected by chance (Fig. 5i, 0.2% of shuffled coordinates), and consistent with a failure to evict histone octamers at these locations.

While there is a relationship between nucleosome occupancy and chromatin accessibility, these are not entirely interchangeable concepts^40,41^. Since Fiber-seq is capable of measuring both features at bp – kb scales on the same DNA molecule^36–38^, we examined its signal at lost, maintained, or gained ATAC sites. Of the 20,501 ATAC-seq sites lost in ARID1A KO cells, 30.5% also show significantly increased nucleosome occupancy in Fiber-seq, while most are unchanged (Fig. 5j). Of the 77,116 ATAC-seq sites present in both parental and ARID1A KO cells, 16.8% nevertheless have significantly increased nucleosome occupancy in Fiber-seq (Fig. 5k). Finally at the 12,871 ATAC-seq sites gained in the KO cells, this is not accompanied by a significant change in nucleosome occupancy in either direction (Fig. 5l). Together, these data indicate that these assays provide overlapping but distinct readouts of chromatin state.

### Nucleosome occupancy changes are evident at sites of TOP2A binding

To determine whether this feature of ARID1A loss is related to TOP2A redistribution, we interrogated nucleosome occupancy at TOP2A-bound sites in RPE1 and ARID1A KO cell lines. We observed that sites where TOP2A is lost in the ARID1A KO cells often have increased nucleosome occupancy in the ARID1A KO cells, independent of ARID1A binding (Fig. 6a,b). Interestingly, we also identified sites where TOP2A is gained or maintained in the KO cells that show altered nucleosome occupancy (Fig. 6c,d).

**Fig. 6:**
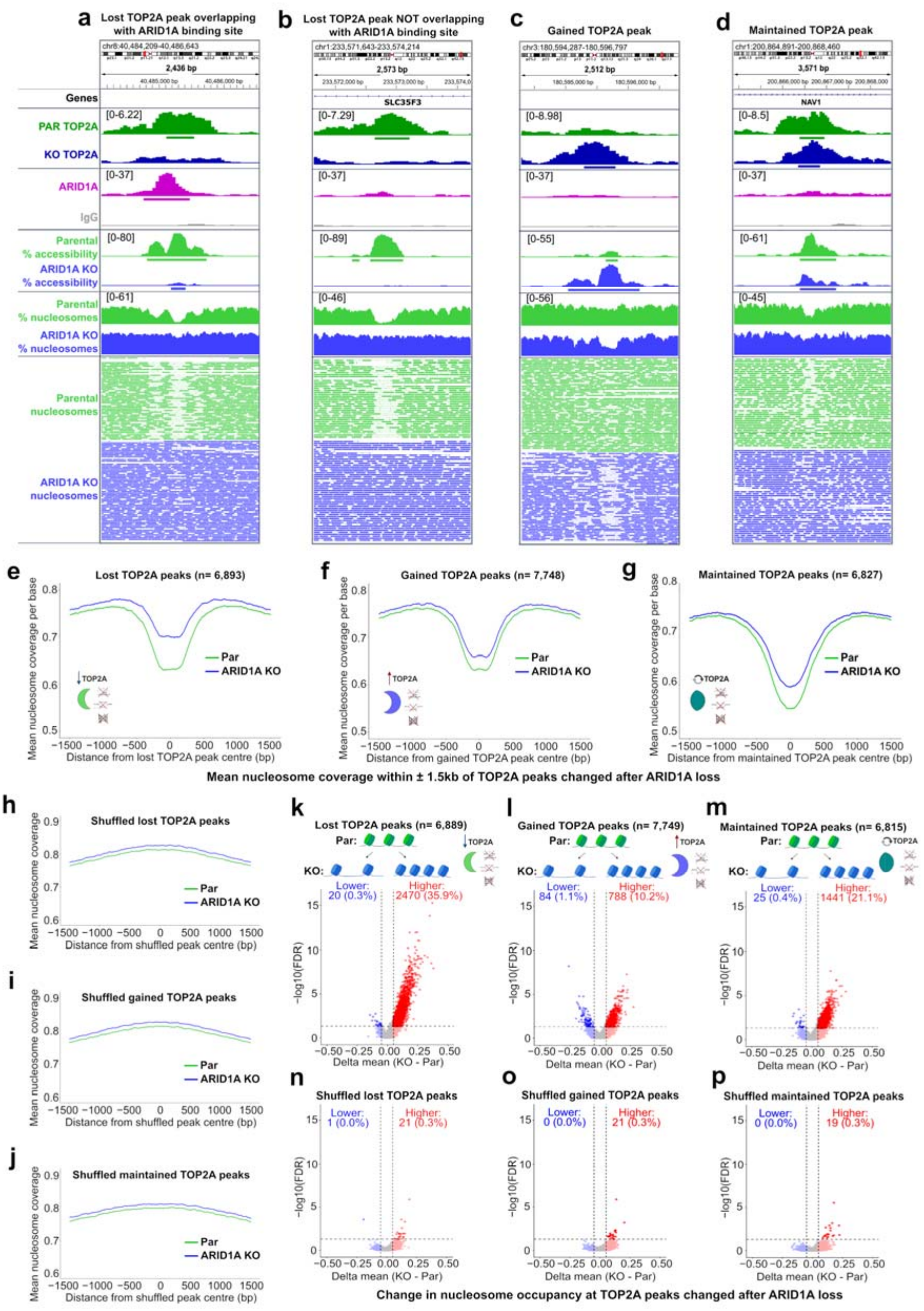
Changes in TOP2A binding correlate with altered nucleosome occupancy after ARID1A loss. **a** – **d** Representative genome tracks of nucleosomes from individual fibers, % accessibility, % nucleosome coverage, and TOP2A CUT&RUN mapping, where RPE1 parental data is shown green and ARID1A KO data in blue. ARID1A (purple) and IgG (grey) were mapped in parental RPE1 cells. **e** – **j** Signal plots showing the per-base nucleosome coverage +/- 1.5 kb of the centre of TOP2A peaks that were lost (e), gained (f), or maintained (g) after ARID1A loss, as well as the background signal at respective shuffled peaks (h – j). **k** – **p** Volcano plots showing delta mean and -log10 of false discovery rate (-log10(*FDR*)) of nucleosome occupancy in ARID1A KO versus parental RPE1 cells within +/- 500 bp of the centre of TOP2A peaks that were lost (k), gained (l) or maintained (m) after ARID1A loss, and the at the respective shuffled peaks (n – p). Significantly altered sites (delta mean < -0.05 or > 0.05, FDR < 0.1) are coloured in blue for lower and red for higher nucleosome occupancy, with number of sites shown on top.

To look at this more quantitatively, sites were divided according to whether TOP2A is gained, lost, or maintained in ARID1A KO cells. We excluded sites with differentially expressed genes, G4s, or R loops to avoid the confounding effects of each element in this analysis. When the difference in nucleosome occupancy was measured at these sites, we found an increase in nucleosome occupancy at TOP2A-bound sites, regardless of whether these are gained, lost or maintained in the ARID1A KO. Notably, the differences were most dramatic in the TOP2A sites lost in ARID1A KO cells (Fig. 6e-g) and more than expected by chance (Fig. 6h-j). As expected from the mapping analyses (Fig. 3), only a subset of these sites had ARID1A stably bound in the parental cells (Fig. 6a,b, and Supplementary Fig. 6a).

By analysing individual sites, we found that nucleosome occupancy is higher in a substantial number of locations (Fig. 6k-m), with around 36% of sites where TOP2A is lost showing significant nucleosome occupancy increase (Fig. 6k). This could represent a loss of accessibility preventing TOP2A association. However, this trend is also apparent in sites where TOP2A peaks are gained, with 10% showing increased nucleosome occupancy and only 1% showing a decrease (Fig. 6l). Using shuffled coordinates, this trend is not apparent (Fig. 6n-p), indicating that ARID1A loss locally alters nucleosome occupancy at sites of TOP2A binding.

To look for other relationships, we measured the difference in nucleosome occupancy at a range of other features, such as direct repeats. Fewer than 2% of these sites showed changes in nucleosome occupancy in ARID1A KO cells (Supplementary Fig. 6b), further supporting the notion that the impact of ARID1A loss is limited to specific genomic locations. Together, these results are consistent with ARID1A loss leading to focal changes in nucleosome occupancy, which influence TOP2A binding.

### ARID1A-dependent nucleosome gain coincides with cohesin and TOP2A redistribution

There is an interplay between CTCF and cohesin binding, nucleosome occupancy, and TOP2 binding (*e.g*., ^4,7,42^). Moreover, we and others previously identified a link between SWI/SNF and cohesin^13,15–17,19^ and found that the global distribution of cohesin is altered when ARID1A is deficient ^14,18,19^. These data raise the possibility that ARID1A-dependent alterations in cohesin binding patterns are related to the changes in TOP2A and nucleosome occupancy observed here.

To explore this possibility, we used CUT&RUN mapping of RAD21 (cohesin) and CTCF in RPE1 parental and ARID1A KO cells^19^. Using consensus peaks present in 2 out of 3 replicates, we found a subset of regions in which RAD21 binding is lost and another set of sites where RAD21 binding is gained^19^ (Fig. 7a). We also found changes in CTCF occupancy, although substantially fewer^19^ (Supplementary Fig. 7a). We then intersected these RAD21 or CTCF datasets with TOP2A binding sites in the parental and ARID1A KO cells. As expected, these show a relationship, with RAD21 peaks and TOP2A peaks frequently co-localised (Fig. 7b-e and Supplementary Fig. 7b-e). Notably, we observe sites where RAD21 binding is altered in ARID1A KO cells that coincide with sites of altered nucleosome occupancy and TOP2A binding (Fig. 7f-h).

**Fig. 7:**
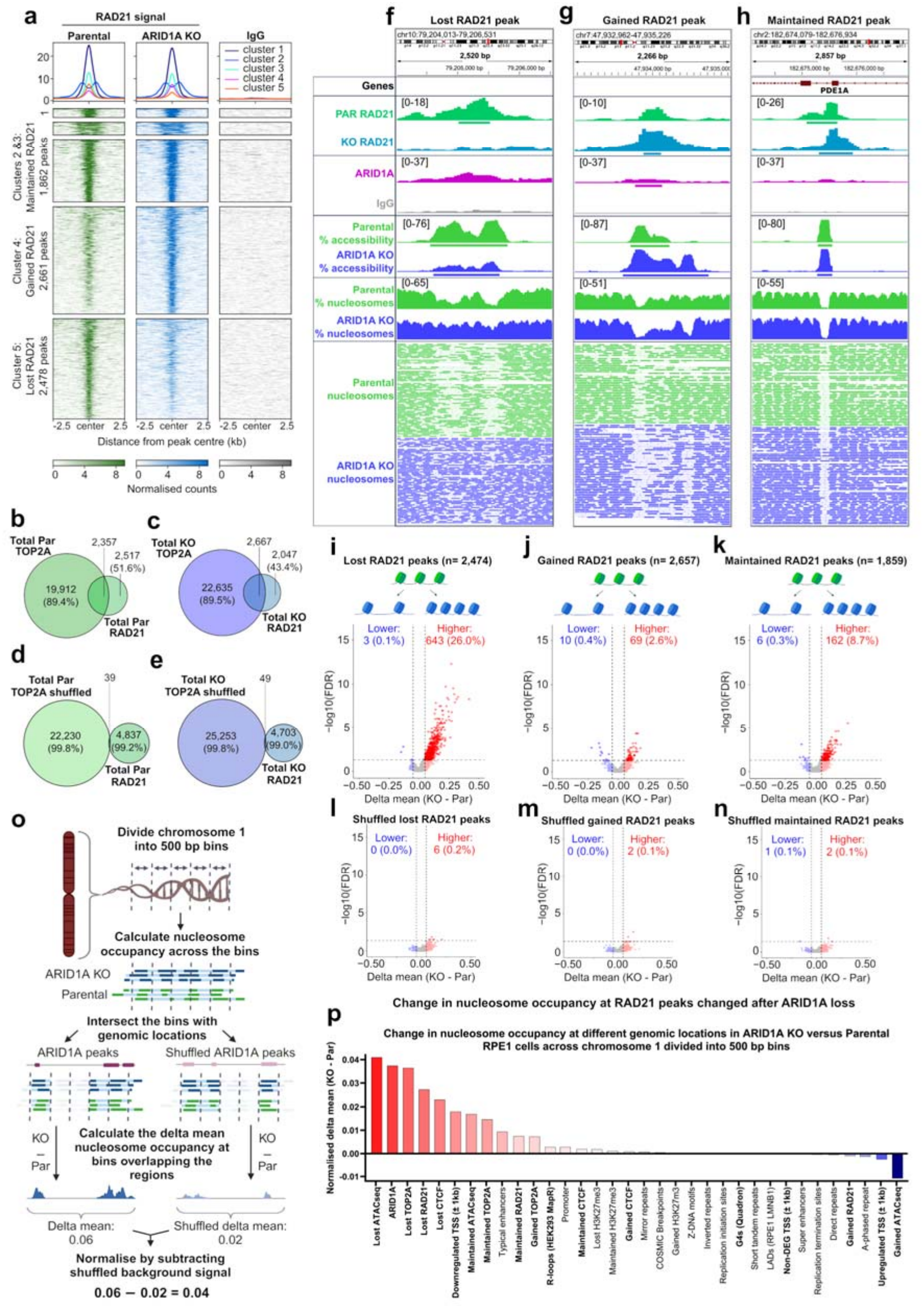
Changes in nucleosome occupancy after ARID1A loss occurs at sites with altered cohesin binding. **a** Heatmap showing the mean RAD21 CUT&RUN signal for RPE1 parental (green), ARID1A KO (blue) and parental IgG control (grey) at combined parental and ARID1A KO RAD21 consensus peaks. Average signal within each cluster is shown on top. **b** – **e** Venn diagrams showing the overlap between TOP2A and RAD21 consensus peaks mapped in either parental (b) or ARID1A KO (c) cells, as well as overlap of RAD21 peaks with shuffled TOP2A peaks from parental (d) or ARID1A KO cells (e). **f** – **h** Representative genome tracks of nucleosomes from individual fibers, % accessibility, % nucleosome coverage, and RAD21 CUT&RUN mapping, where RPE1 parental data is shown in green and ARID1A KO data in blue. ARID1A (purple) and IgG (grey) were mapped in parental RPE1 cells. **i** – **n** Volcano plots showing delta mean and -log10 of false discovery rate (-log10(*FDR*) of nucleosome occupancy in ARID1A KO versus parental RPE1 cells +/- 500 bp of the centre of RAD21 peaks that were lost (i), gained (j) or maintained (k) after ARID1A loss, and the at the respective shuffled peaks (l – n). Significantly altered sites (delta mean < -0.05 or > 0.05, FDR < 0.1) are coloured in blue for lower and red for higher nucleosome occupancy, with number of sites shown on top. **o** Schematic depicting how the nucleosome occupancy changes within 500 bp bins of chromosome 1 were intersected with different genomics locations and mapping data. **p** Bar chart showing the shuffle-background normalised delta mean ([KO mean – shuffled KO mean] – [Par mean – shuffled Par mean]) of nucleosome occupancy at different genomic locations. The features studied in more detail are highlighted in bold. Feature peaks were expanded 10 bp on both sides before intersecting with the bins and the mean of 200 permutations of shuffled peaks was used as the background for each feature.

We next looked at the relationship between ARID1A-dependent nucleosome occupancy and RAD21 binding. We quantified the difference in nucleosome occupancy at RAD21 or CTCF binding sites in the parental and ARID1A KO cells using the same approach as above. As at TOP2A binding sites, nucleosome occupancy was altered at RAD21 and CTCF bound locations in the ARID1A KO cells (Fig. 7i-k and Supplementary Fig. 7f-h), and more than expected by chance (Fig. 7l-n and Supplementary Fig. 7i-k). Notably, the most dramatic differences in nucleosome occupancy were observed at sites where RAD21 binding is lost in the ARID1A KO cells (Fig. 7i).

ARID1A loss therefore leads to increased nucleosome occupancy in a subset of genomic locations, and our directed analysis showed that this increased occupancy is often located at sites where ARID1A, RAD21, and/or TOP2A are bound. To determine whether there were other associations that we were missing, we took an unbiased approach to identify features that are associated with regions of increased or decreased nucleosome occupancy in the ARID1A deficient cells (Fig. 7o,p and Supplementary Fig. 7l). To do this, we divided chromosome 1 into 500 bp bins and categorised them according to features such as R loops, G quadruplexes, Z-DNA, direct repeats, inverted repeats, mapped histone PTMs, and lamin-associated domains (LADs). We also included CTCF, H3K27me3, TOP2A, ATAC-seq data, and RAD21 mapping data from both parental and KO cells, and divided these by peaks that were gained, lost or maintained in the ARID1A KO cells. The difference in nucleosome occupancy between the KO and parental cells for each category was then calculated (Fig. 7o). As expected, the changes in ATAC-seq correlated with change in nucleosome occupancy (Fig. 7p and Supplementary Fig. 7l). Strikingly, we find that the next categories with the greatest increase in nucleosome occupancy are 1) ARID1A peaks, 2) TOP2A peaks that are lost in the ARID1A KO cells, and 3) RAD21 or 4) CTCF peaks that are lost in the ARID1A KO cells (Fig. 7p).

In addition, we find that sites where TOP2A and RAD21 are maintained in the ARID1A KO cells also have a smaller but marked increase in nucleosome occupancy (Fig. 7p). Increased occupancy is also apparent at TOP2A sites gained in ARID1A KO cells, whereas RAD21 peaks that are gained in the ARID1A KO show a very slight decrease in nucleosome occupancy. Upregulated and downregulated TSS also show altered nucleosome occupancy, although interestingly, the mean difference is not as great as at sites that lost TOP2A, RAD21 or CTCF.

Notably, very few features are associated with decreased nucleosome occupancy in the ARID1A KO (Fig. 7p and Supplementary Fig. 7l). Taken together, these data identify an ARID1A-dependent impact on nucleosome occupancy that is specifically related to TOP2A and cohesin binding patterns.

## DISCUSSION

These data support a model in which ARID1A loss alters nucleosome occupancy and cohesin binding at a subset of loci, creating topological constraints that redistribute TOP2A and therefore alter sensitivity to topoisomerase II poisons such as ETP (Figure 8). The redistribution patterns of both RAD21 and TOP2A are spatially correlated with regions of increased nucleosome density. Sensitivity to ETP correlates with changes in chromatin-bound TOP2, which in turn correlate with chromatin bound histone levels. Together, these data suggest that disrupted chromatin remodelling leads to altered cohesin positioning and torsional stress, ultimately driving TOP2A redistribution.

**Fig. 8:**
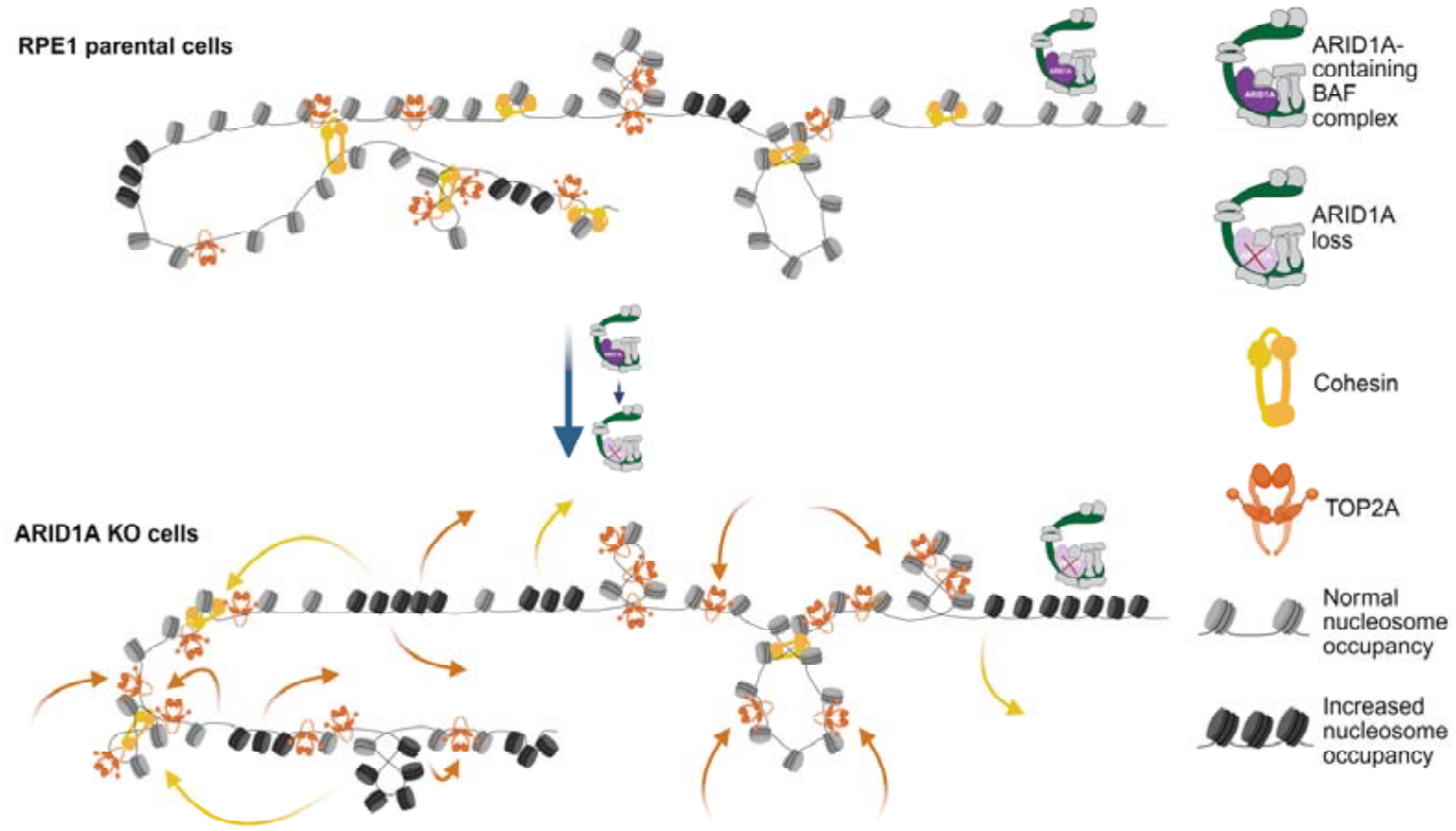
Schematic of changes in ARID1A KO cells. Model of chromatin patterns in RPE1 cells (top), showing areas where cohesin, TOP2A, and ARID1A are bound. In the absence of ARID1A (bottom), new regions of increased nucleosome occupancy (dark grey nucleosomes) are frequently apparent at sites where ARID1A, cohesin ,or TOP2A are no longer bound, and new cohesin and TOP2A binding sites are detected. See Discussion for details.

The increased nucleosome occupancy observed at ARID1A-bound sites when ARID1A is lost suggests a potential biochemical explanation for the redistribution of TOP2A and RAD21. SWI/SNF remodellers are capable of both sliding nucleosomes in *cis* and transferring histone octamers in *trans*^43^. Using reconstituted *in vitro* assays with BAF, ARID1A was recently shown to be dispensable for nucleosome sliding but required for histone octamer transfer^39^. A failure to eject histone octamers in ARID1A-deficient cells thus provides a plausible mechanism for the focal accumulation of nucleosomes detected by Fiber-seq. Regions of increased nucleosome occupancy would therefore mark sites of failed ARID1A-dependent octamer eviction. While many of the affected sites are not stably bound by ARID1A in the parental cells, transient or intermittent BAF occupancy would likely be sufficient to maintain appropriate nucleosome density, which is, in turn, required to promote RAD21 and TOP2A loading or binding. Without ARID1A, increased nucleosome occupancy is apparent at sites where these factors are no longer able to bind.

ARID1A-deficient cells accumulate R-loops and SWI/SNF activity helps to resolve R-loop mediated transcription-replication conflicts^21,44,45^. Because R-loops form preferentially in regions of negative superhelicity and help to absorb it, they have been proposed to act as reversible buffers of topological stress^46^. One interesting possibility, therefore, is that R-loop accumulation in ARID1A-deficient cells represents a coping mechanism to manage the increased torsional stress arising from altered nucleosome occupancy and cohesin distribution. However, this buffering would come at a cost, since R-loops in ARID1A-deficient cells are associated with increased replication-associated genome instability^21,44^. Consistent with a functional relationship, we find that TOP2A signal is elevated at R-loop sites in ARID1A-deficient cells (Fig. 4).

The relationship between ARID1A loss and TOP2 poison sensitivity is not shared in all cell lines. In most of our isogenic cell line models, ARID1A deficiency increased chromatin-bound TOP2A and ETP sensitivity, but had the opposite effect in U2OS cells. This context dependence is consistent with reports showing that ARID1A deficiency can result in increased sensitivity or resistance to TOP2 poisons^24–26^, and consistent with the broad, almost bimodal, distribution of ETP sensitivity in ARID1A deficient cancer cell lines (Fig. 1). Of note, U2OS cells maintain telomeres through the alternative lengthening of telomeres (ALT) pathway and are deficient in ATRX which, alongside its binding partner DAXX, is a chaperone for histone H3.3^47^. Defects in the ATRX-DAXX-H3.3 axis cause loss of telomeric heterochromatin, and ARID1A was shown to influence H3.3 maintenance^48^. We predict therefore that ARID1A loss might reshape chromatin structure and TOP2A binding patterns differently in ALT backgrounds, and it will be of interest to determine whether this impact of ARID1A loss on ETP resistance extends to other ALT cell lines.

The relationship between ARID1A status and TOP2A binding has the potential to be fluid. Topoisomerases respond dynamically to chromatin architecture, which is itself shaped by cellular state and environmental signals. The impact of ARID1A loss on chromatin-bound TOP2A and sensitivity to TOP2 poisons will therefore be an important aspect of ARID1A deficiency but may vary across contexts and therefore be challenging to predict. These data add a further consequence of ARID1A loss beyond its established roles in transcription and DNA repair. At single-molecule resolution, we identify focal gains in nucleosome occupancy that reshape the landscape of chromatin, creating increased reliance on TOP2A in the absence of ARID1A. These features may therefore serve as biomarkers for selecting ARID1A-mutant tumours most likely to respond to TOP2 poisons.

## METHODS

### Cell culture

hTERT-RPE-1 (RPE1) parental (ATCC: CRL-4000) and ARID1A KO^30^ cell lines were cultured in Dulbecco’s Modified Eagle’s Medium/Nutrient Mixture F-12 Ham (DMEM/F-12) (Merck), supplemented with 10% FBS (Gibco), 200 µM Glutamax (Gibco), 0.26% sodium bicarbonate (Gibco). HCT116 parental (Horizon Discovery: CCL-247) and ARID1A KO (Horizon Discovery: 8289) and ES-2 parental and ARID1A KO cell lines (this study) were cultured in McCoys 5A Modified Media (Merck) supplemented with 10% FBS (Gibco) and 0.12% sodium bicarbonate (Gibco). U2OS parental (ATCC: HTB-96) and ARID1A KO (this study) cell lines were cultured in DMEM, High glucose (ThermoFisher), supplemented with 10% FBS (Gibco). TOV21G parental (ATCC: CRL-3577) and empty vector and ARID1A re-expressing clones^29^ were cultured in a mixture of MCDB 105 Medium (Merck) reconstituted in sterile cell culture water (Merck) supplemented with 0.15% sodium bicarbonate (Gibco) and Medium 199 (Merck) supplemented with 0.22% sodium bicarbonate (Gibco) in 1:1 (v/v) ratio, supplemented with 15% FBS (Gibco). All media were supplemented with 1% penicillin/streptomycin (Merck). Cell lines were routinely tested for mycoplasma and maintained at 37°C humidified incubator with 5% CO_2_.

### Proliferation assays

Cell lines were detached with trypsin and seeded into Nunclon Delta-treated 96-well plates (ThermoFisher) at 750 cells/well for RPE1 and U2OS parental and ARID1A KO cell lines, and HCT116 parental cell line or at 1,500 cells/well for HCT116 ARID1A KO cell line and ES-2 and TOV21G isogenic cell lines. After 24 hours (h), cells were treated with etoposide (Selleck Chemicals) dissolved in DMSO, or DMSO solvent control, with DMSO concentration maintained at 0.2%.

For live cell imaging, plates were placed in an Incucyte SX5 (Sartorius) in 37°C, 5% CO_2_ humidified incubator and imaged with 10x objective every 4h for 168h, where the % confluency was used as a readout of proliferation.

For the sulforhodamine B (SRB) assay, plates were incubated for 120h, before fixing with cold trichloroacetic acid at 3.33% final concentration at 4°C overnight. Plates were washed with tap water and allowed to dry completely at ambient temperature, stained with 0.57% (w/v) SRB solution in 1% acetic acid for 1h at ambient temperature, and excess dye washed off with 1% acetic acid. After drying completely, the dye was solubilised with 100 µL 10 mM Tris-HCl (pH = 9.5) and the colour intensity of each well, corresponding to the concentration of basic amino acid residues, was analysed at 565 nm absorbance using SpectraMax Microplate Absorbance Reader (PerkinElmer).

Three technical replicates were performed per biological replicate; data was analysed using GraphPad Prism (v11.0.2) and normalised to the 0 h timepoint for live cell imaging experiments or to DMSO-treated wells for SRB assays.

### Flow cytometry

Cells were seeded in 6-well plates at 3 x 10^5^ cells/well. After 24h, growth media was collected, cells were detached with trypsin and combined with the collected media. Cells were centrifuged for 5 minutes (min) at 300 x *g*, washed twice with PBS and fixed by adding cold 70% ethanol dropwise while gently vortexing, before incubating at -20°C for 24h. Cells were pelleted, washed twice with cold PBS, and treated with 5 µg/mL propidium iodide (Sigma) and 0.1 mg/mL RNase A (New England Biolabs) in PBS for 30 min at 37°C. The cells were filtered and analysed on a BD LSR II flow cytometer using BD FACSDiva software (BD Biosciences). Data was analysed with FlowJo Software 10.10.0 (BD Biosciences).

### Western blotting

For immunoblotting whole cell extracts, approximately 1 x 10^6^ cells were harvested with trypsin, pelleted, and incubated in lysis buffer containing 10% glycerol, 50 mM Tris-HCl (pH = 7.4), 150 mM NaCl, 0.5% NP-40 Alternative (Merck), 1 mM MgCl_2_, 0.25 U/µL benzonase nuclease (Merck), supplemented with protease (cOmplete) and phosphatase (PhosSTOP) inhibitor cocktails (Merck) for 45 mins on ice. The protein suspension was centrifuged at 16,000 x *g* at 4°C for 15 mins and supernatant was collected and used for Western blotting. For subcellular fractionation, cells were seeded in 15 cm^2^ cell culture dishes at 2 x 10^6^ or 3 x 10^6^ cells/plate for RPE1 parental and ARID1A KO cells, respectively and at 3.5 x 10^6^ or 3 x 10^6^ cells/plate for U2OS parental and ARID1A KO cells, respectively and incubated for 24h. If indicated, 5 µM etoposide (Selleck Chemicals) was added, and cells incubated at 37°C for 1h before harvesting. For cell cycle synchronisation, cells were treated with 1 µM Palbociclib for 18 h for G1 enrichment or with 9 µM RO-3306 for 19 h for G2 enrichment. Cells were washed twice with PBS, pelleted and flash-frozen on dry ice. Fractionation was carried out at 4°C using Subcellular Protein Fractionation Kit for Cultured Cells (ThermoFisher, 78840) according to manufacturer’s protocol at the reagent volumes corresponding to 20 µL packed cell volume. All buffers contained protease inhibitor cocktail (ThermoFisher). Cell pellets were resuspended in cold cytoplasmic extraction buffer (CEB), incubated for 10 mins on rotator and centrifuged at 500 x *g* for 5 mins before harvesting the cytoplasmic fraction. The remaining pellet was suspended in cold membrane extraction buffer (MEB), vortexed briefly and incubated for 10 mins on rotator. The membrane extract was harvested by centrifuging at 3000 x *g* for 5 mins, before adding cold nuclear extraction buffer (NEB), vortexing and incubating for 30 mins on rotator. The solution was centrifuged at 5000 x *g* for 5 mins and the soluble nucleoplasmic fraction removed. The remaining pellet was resuspended in chromatin-bound extraction buffer containing CaCl_2_ and micrococcal nuclease, vortexed and incubated at room temperature for 15 mins, before vortexing and collecting the chromatin-bound protein fraction by centrifuging at 16,000 x *g* for 5 mins. Protein content was estimated using Bradford assay (Bio-Rad) according to manufacturer’s protocol.

Approximately 20 µg of protein was used per sample for whole cell extracts. For subcellular fractions from asynchronous cells, 10 µg of nucleoplasmic and cytoplasmic and 5 µg chromatin-bound fractions were used. For G1-arrested cells, 60 µg of nucleoplasmic and cytoplasmic and 30 µg chromatin-bound fractions were used, and 5 µg of chromatin-bound fractions for G2-arrested cells. Samples were denatured at 95°C for 5 mins in Laemmli Sample Buffer (LSB) containing 25 µM DTT. Proteins were separated via SDS-polyacrylamide gel electrophoresis and transferred to 0.2 µm nitrocellulose membranes (Amersham) followed by incubation with Ponceau S solution (Merck) to ensure successful protein transfer. The membranes were washed three times with TBS buffer containing 0.1% Tween-20 (TBS-T) and blocked with 5% milk in TBS-T for 1h with gentle rocking. Membranes were incubated with antibodies against ARID1A (1:1,000, Cell Signalling D2A8U), α-tubulin (1:5,000, Abcam ab7291), TOP2A (1:10,000, Abcam AB52934), TOP2B (1:5000, Abcam AB72334), TDP2 (1:1000, Tebubio MAB8794), H4 (1:1,000, Abcam AB7311), H3 (1:1,000, Abcam AB24834), Lamin A/C (1:5,000, ThermoFisher 10298-1-AP), GAPDH (1:2,500, Abcam AB9485) in 5% milk in TBS-T overnight at 4°C with gentle rocking. The membranes were then washed three times with TBS-T and incubated with horseradish peroxidase (HRP)-conjugated secondary antibodies against the appropriate species (1:5,000, rabbit: Agilent P0448, mouse: Agilent P0260). Membranes were then washed three times with TBS-T and proteins were imaged using an iBright CL750 imager (Thermo Fisher Scientific) using Immobilon Crescendo HRP chemiluminescence substrate (Merck).

### Proteomic analyses

Whole cell and chromatin-bound proteomics were carried out as previously described^29^. For the remaining datasets the analysis was performed as follows. The cell lines were grown in 15 cm^2^ cell culture dishes until 80 – 90% confluency. The cells were harvested with trypsin, washed with PBS and the pellets were flash frozen and stored at -70°C until downstream analysis.

#### Chromatin enrichment

Flash frozen cell pellets were thawed on ice and resuspended in nuclear extraction buffer (15 mM Tris-HCl pH7.5, 60 mM KCl, 15 mM NaCl, 5 mM MgCl2, 1 mM CaCl2, 250 mM sucrose, 0.3% NP-40, freshly supplemented with 1 mM DTT and Halt Protease and Phosphatase inhibitor (Thermo Scientific) and incubated on ice for 5 min. Nuclei were collected by centrifugation (600 rcf, 5 min at 4°C), washed once with nuclear extraction buffer without NP-40 pelleted again, then re-suspended in pre-chilled hypotonic buffer (3 mM EDTA, 0.2 mM EGTA and freshly supplemented with 1 mM DTT and Halt Protease and Phosphatase inhibitor) and incubated on ice for 30 min to release chromatin. Chromatin was pelleted for 5 min at 1,700 rcf at 4°C cooled centrifuge and subsequently washed twice with hypotonic buffer.

#### MS sample preparation and TMT labelling

Whole cell or chromatin pellets were solubilised using probe sonication in lysis buffer 100 mM triethylammonium bicarbonate (TEAB), 1% sodium deoxycholate (SDC), 10% isopropanol, 50 mM NaCl, 1:1,000 Pierce Universal Nuclease (Thermo Scientific) supplemented with Halt Protease and Phosphatase inhibitor. Protein concentration was measured with the Quick Start™ Bradford protein assay (Bio-Rad) following the manufacturer’s protocol. Protein with an equal contribution from each individual sample were reduced with 5 mM tris-2-carboxyethyl phosphine (TCEP) for 1 hour, followed by alkylation with 10 mM iodoacetamide (IAA) for 30 min, then digested by adding trypsin (Pierce) at final concentration 75 ng/μL to each sample and incubating the samples for 18 hours at RT. For each sample, 30 μg was allocated and peptides were labelled with TMT-10plex or TMTpro multiplexing reagents (Thermo Scientific) according to the manufacturer’s protocol. Once the samples were combined, SDC was precipitated by adding formic acid (FA) to a final concentration of 2% (v/v), followed by centrifugation at 10,000 rpm for 5 min. The supernatant containing TMT-labelled peptides was dried using a centrifugal vacuum concentrator.

#### High-pH reversed-phase peptide fractionation and liquid chromatography–mass spectrometry analysis

Prior to MS, TMT-labelled peptides were fractionated with high-pH reversed-phase (RP) chromatography using the Waters XBridge C18 column (2.1 × 150 mm, 3.5 μm) on a Dionex UltiMate 3000 high-performance liquid chromatography (HPLC) system. Mobile phase A was 0.1% ammonium hydroxide (v/v), mobile phase B was 100% acetonitrile and 0.1% ammonium hydroxide (v/v). Peptide separation was performed with a gradient elution at 200 μL/min with the following steps: isocratic for 5 min at 5% phase B, gradient for 40 min to 35% phase B, gradient to 80% phase B in 5 min, isocratic for 5 min, and re-equilibrated to 5% phase B. Fractions were collected in a 96-well plate every 42 s to a total of 65 fractions, then concatenated into 12 fractions, dried and reconstituted in 0.1% TFA.

#### LC-MS Analysis

LC-MS analysis was performed on the Dionex UltiMate 3000 UHPLC system coupled with the Orbitrap Fusion Lumos or Orbitrap Ascend mass spectrometers (Thermo Scientific). Samples were analysed with the EASY-Spray C18 capillary column (75 μm × 50 cm, 2 μm) at 50 °C. Mobile phase A was 0.1% formic acid and mobile phase B was 80% acetonitrile, 0.1% formic acid. The gradient separation method was as follows: 150 min gradient up to 38% B, for 10 min up to 95% B, for 5 min isocratic at 95% B, re-equilibration to 5% B in 10 min, for 10 min isocratic at 5% B. Precursors between 375 and 1500 m/z were selected with a mass resolution of 120 000, automatic gain control (AGC) of 4 × 105, and IT (injection time) of 50 ms, with the top speed mode in 3 s for high collision dissociation (HCD) fragmentation with a quadrupole isolation width of 0.7 Th (Thomson unit). The collision energy was set at 35% (TMTpro) or 38% (TMT-10plex), with AGC at 1 × 105 and IT at 86 ms. The samples were analysed on an Orbitrap Fusion Lumos had following settings: A Dionex Ultimate 3000 system and mass spectrometer (Thermo Scientific) were used for data acquisition. From each fraction 10 μl was injected onto a C18 trapping column (Acclaim PepMap 100, 100 μm × 2 cm, 5 μm, 100 Å) at a 10 μL/min flow rate. The samples were subjected to a low-pH gradient elution on a nanocapillary reversed phase column (Acclaim PepMap C18, 75 μm × 50 cm, 2 μm, 100 Å) at 45°C. Mobile phases A and B were 0.1% formic acid and 80% acetonitrile, 0.1% formic acid respectively. The separation was performed at 300 nl/min flow rate and 90 min gradient from 5% to 38% phase B followed by 10 min up to 95% phase B, isocratic for 5 min at 95% B, re-equilibrated to 5% phase B in 5 min, and isocratic for 10 min at 5% phase B. MS1 scans were collected with mass resolution of 120,000, automatic gain control of 4 × 105, and injection time of 50 ms. Precursor ions (Top Speed mode, 3 s) were fragmented with collision-induced dissociation (CID) with a quadrupole isolation width of 0.7 Th (Thomson unit). Collision energy was set at 35%, with AGC at 1 × 104 and IT at 50 ms. Quantification was obtained at the MS3 level with higher-energy collisional dissociation (HCD) fragmentation of the top 7 most abundant CID fragments isolated with synchronous precursor selection (SPS). Quadrupole isolation width was set at 0.7 Th, collision energy was applied at 65%, and the AGC setting was at 1 × 105 with IT at 105 ms. The HCD MS3 spectra were acquired for the range 100-500 m/z with a resolution of 50,000. Targeted precursors were dynamically excluded for further fragmentation for 45 s with 7 ppm mass tolerance. The samples analysed on Orbitrap Ascend had following settings: MS1 scans were performed over a mass range of m/z 400–1600 at 120,000 resolution in the Orbitrap, with standard AGC settings and automatic injection times. Ions with charge states +2 to +6 were included. Dynamic exclusion was set to 45 seconds with a repeat count of 1, a ±10 ppm mass tolerance, and isotopes were excluded from further analysis.

MS2 spectra were acquired in the ion trap using a Turbo scan rate, with 32% HCD collision energy and a maximum injection time of 35 ms. Real-time database searching against Homo sapiens (canonical and isoforms) was conducted using the Comet search engine, considering tryptic peptides with a maximum of 1 missed cleavage. Static modifications were set for carbamidomethylation of C (+57.0215 Da) and TMTpro labelling on K and N-termini (+304.207 Da). Variable modifications included deamidation of N/Q (+0.984 Da) and oxidation of M (+15.9949 Da), allowing up to 2 variable modifications per peptide. A close-out feature was enabled, limiting to 4 peptides per protein. SPS10-MS3 scans were performed on selected precursors using the Orbitrap at 45,000 resolution with 55% HCD collision energy, a 200% normalized AGC target, and a 200 ms maximum injection time. Data were collected in centroid mode with single micro-scan acquisition.

#### Database search and protein quantification

The SequestHT and Comet search engines were used to analyze the acquired spectra in Proteome Discoverer 2.4 and 3.0 (Thermo Scientific) for protein identification and quantification. The precursor mass was set to 20 ppm and fragment mass tolerance was 0.5 Da. Spectra were searched for fully tryptic peptides with maximum 2 missed-cleavages. TMT-10plex or TMTpro at N-term and Carbamidomethyl at Cys were defined as static modifications, while dynamic modifications included oxidation of Met, Deamidation of Asn/Gln, TMTpro or Acetyl at Lys residue. Peptide confidence was estimated with the Percolator node. Peptide FDR was set at 1% and validation was based on q-value and target-decoy database search. Spectra were searched against reviewed UniProt human protein entries. The reporter ion quantifier node included a TMT quantification method with an integration window tolerance of 15 ppm and integration method based on the most confident centroid peak at the MS3 or MS2 level. Only unique peptides were used for quantification, considering protein groups for peptide uniqueness. Peptides with average reporter signal-to-noise >3 were used for quantification. The data was normalised to total loading at the proteome level. Relative abundances were calculated by dividing normalised protein/peptide abundances by the average abundance of all TMT channels per biological replicate.

#### Comparative omics analyses

Log2 fold change (Log2FC) of ARID1A deficient versus proficient clones of each cell line were used to compare the whole cell and chromatin-bound protein changes after ARID1A loss across the cell lines. Heatmaps of the Log2FC were generated using GraphPad Prism (v11.0.2).

### CUT&RUN sequencing

CUT&RUN (Cleavage Under Targets & Release Using Nuclease) sequencing was performed following the CUT&RUN Assay Kit Protocol (Cell Signalling Technology) with the following modifications. RPE1 parental and ARID1A KO cells were seeded at 1 x 10^6^ or 1.5 x 10^6^ cells/dish in 10 cm dishes and grown for 24h to approximately 70% confluency. Validation experiments in RPE1 parental cells included treating cells with 5 µM of etoposide (Selleck Chemicals) or equivalent concentration of DMSO for 1h at 37°C (Lago et al., 2025) before harvesting or performing cross-linking with 0.1% formaldehyde on ice for 1 min. For samples used in our analysis, catalytically active TOP2A was trapped on chromatin covalently by adapting CC-seq methods^33^, in which cells were pre-treated with 5 µM MG132 (Merck) for 90 mins, harvested with Accutase (ThermoFisher), counted, and incubated in suspension with 5 µM MG132 and 100 µM etoposide (Selleck Chemicals) for 20 mins at 37°C. In total, 2 x 10^5^ cells were harvested per reaction and bound to concanavalin A beads. The beads were incubated with IgG isotype control (1:20, Cell Signalling 66362), TOP2A (1:10, Abcam AB52934) or H3K27me3 (1:50, Cell Signalling 9733) antibodies at 4°C on nutator overnight. DNA digestion with MNase was performed in an ice water bath for 30 minutes. Salt content of samples was adjusted to 500 mM NaCl and RNase A (ThermoFisher) was used to digest RNA at 37°C for 20 mins. SDS (sodium dodecyl sulfate) and Proteinase K (Cell Signaling Technology) were added, and samples were incubated at 50°C for 1 hour. DNA was extracted using phenol/chloroform and precipitated in 100% ethanol^49^. Libraries were prepared using the NEBNext Ultra II DNA library prep kit for Illumina (New England Biolabs), profiled using the Agilent TapeStation D1000 high sensitivity ScreenTape on the Agilent 4150 TapeStation System, and sequenced on the Illumina Novaseq 6000 with paired-end reads (150 bp in length) by Novogene (Novogene Corporation Inc. UK).

### CUT&RUN analysis

Fastq reads were trimmed using TrimGalore (v0.6.6) (Krueger F, Trimgalore (2023), GitHub repository, https://github.com/FelixKrueger/TrimGalore) using the options --trim-n --paired. The human CHM13-T2Tv1.1 (GenBank GCA_009914755.3) and S. cerevisiae S288C (GenBank GCA_000146045.2) assemblies were combined into one FASTA file, then trimmed reads were mapped using Bowtie2 (v2.4.2) (Langmead & Salzberg, 2012) using the parameters --local --very-sensitive-local --no-unal --no-mixed --nodiscordant --dovetail --soft-clipped-unmapped-tlen --non-deterministic --phred33 -I 50 -X 1500. Reads with more than three mismatches were removed with Sambamba (v0.5.0)^50^, and their corresponding mates removed with Picard tools (v2.23.8) (“Picard Toolkit.” 2019. Broad Institute, GitHub Repository. https://broadinstitute.github.io/picard/). Sam files were converted to bam with SAMtools (v1.11)^51^. Reads mapped to the CHM13-T2Tv1.1 assembly were extracted using BAMtools (v2.5.1)^52^ split. Duplicate reads were removed using Picard if deemed necessary. BAM files from each sample were sorted and indexed using SAMtools.

Bigwig files were made using Deeptools (bamCoverage --extendReads --maxFragmentLength 1500 --binSize 10 –outFileFormat bigwig, v3.1.3)^53^ and normalised by total number of mapped reads (using --scaleFactor parameter). Mean CUT&RUN signal was derived from merging replicate bigwig files using Deeptools (v3.1.3) bigwigAverage.

Significant peak calling was performed on bam files using MACS2 (v2.2.7.1)^54^ callpeak using IgG as control, with options -g 3054832041 -f BAMPE --keep-dup all -q 0.01 --broad --broad-cutoff 0.01. Bedtools (v 2.29.2)^55^ multiinter and merge functions were used to merge peaks that were called in at least 3 out of 4 replicates for TOP2A and H3K27me3. Bedtools shuffle was used to generate shuffled peaks. Screenshots of bigwig files and peaks were taken from IGV (v2.16.0)^56^.

### ATAC-seq data analysis

ATAC-seq datasets from RPE1 and ARID1A KO cells were from^19^ (GEO accession GSE301318). Fastq reads were trimmed using TrimGalore (v0.6.6) (Krueger F, Trimgalore (2023), GitHub repository, https://github.com/FelixKrueger/TrimGalore) using the options --trim-n --paired. The Trimmed reads were mapped to the human CHM13-T2Tv1.1 (GenBank GCA_009914755.3) genome assembly using Bowtie2 (v2.4.2)^57^ using the parameters --local --very-sensitive-local --no-unal --no-mixed --no-discordant --dovetail --soft-clipped-unmapped-tlen --non-deterministic --phred33 -I 50 -X 1500. Reads with more than three mismatches were removed with Sambamba (v0.7.1)^58^, and their corresponding mates removed with Picard tools (v2.23.8)(“Picard Toolkit.” 2019. Broad Institute, GitHub Repository. https://broadinstitute.github.io/picard/). Sam files were converted to bam with SAMtools (v1.11)^59^. Reads mapped to the CHM13-T2Tv1.1 assembly were extracted using BAMtools (v2.5.1)^60^ then split and indexed using SAMtools. BigWig files were made using Deeptools^61^ (bamCoverage --extendReads --maxFragmentLength 1500 --binSize 10 – outFileFormat bigwig, v3.1.3) and normalised by total number of mapped reads using -- scaleFactor parameter. Peak calling was performed on bam files using MACS2 (v2.2.7.1)^54^ callpeak, with options -g 3054832041 -f BAMPE --keep-dup all -q 0.01.

### RNA-seq analysis

RNA-seq datasets from RPE1 and ARID1A KO cells from^19^ (GSE301318) and TOV21G parental, TOV21G empty vector, and TOV21G with reconstituted ARID1A (at low or high expression levels, clones TOV8 and TOV18, respectively) from^29^ (GSE295547). Fastq reads were checked using FastQC (v0.11.9) (Andrews, S. (2010). FastQC: A Quality Control Tool for High Throughput Sequence Data [Online]. http://www.bioinformatics.babraham.ac.uk/projects/fastqc/) and trimmed using TrimGalore (v0.6.6) (Krueger F, Trimgalore (2023), GitHub repository, https://github.com/FelixKrueger/TrimGalore). Residual ribosomal RNA reads were removed using Ribodetector with -e norRNA setting (v0.2.7)^62^ and strandedness was detected using RSeQC (v4.0.0)^63^. Reads were aligned to the human CHM13-T2Tv1.1 (GenBank GCA_009914755.3) using STAR alignment software (v2.7.6a)^64^ and reads mapping to genes were quantified using HTSeqCount (v0.12.4)^65^. Differential analysis of gene expression was calculated in R using DESeq2 (v1.38.3)^66^.

### G4 mapping data analysis

CHM13-T2T Non-B DNA motifs, including G4-Quadron were downloaded as bigBed files from https://s3-us-west-2.amazonaws.com/human-pangenomics/index.html?prefix=T2T/CHM13/assemblies/annotation/nonB/ and then converted to bed files with UCSC package bigBedToBed (v377).

HEK293TN-(GSM5395699), HeLa-(GSM5395711), K562-(GSM5395712), LM2-(GSM5395713) and SW1271-(GSM5395714) BG4 and IgG (GSM5395700) CUT&TAG datasets were obtained from GEO (GSE178668)^67^. Fastq reads were trimmed using TrimGalore (v0.6.6) with the --trim-n –paired options set. Trimmed reads were mapped to the human CHM13-T2Tv1.1 reference genome assembly (GenBank GCA_009914755.3) using Bowtie2 (v2.4.2) with the following parameters --local --very-sensitive-local --no-unal --no-mixed --no-discordant --dovetail --soft-clipped-unmapped-tlen --non-deterministic --phred33 -I 10 -X 700. Reads with more than three mismatches were removed with Sambamba (v0.5.0), and Picard tools (v2.23.8) used to remove their corresponding mates. Sam files were converted to bam and then indexed with SAMtools (v1.11). Bigwig files were generated from bam files using deepTools bamCoverage using --extendReads and --binSize 1 settings and then scaled according to the total number of mapped reads. Significant BG4 peak calling was performed using MACS2 (v2.2.7.1) callpeak using the BG4 bam file and IgG as negative control, with the following options set -g 3054832041 -f BAMPE --keep-dup all -q 0.00001 --broad --broad-cutoff 0.00001.

### R-loop mapping analysis

DRIP-seq and DRIPc-seq datasets in NT2 and K562 were downloaded from GEO accession GSE70189^68^. NT2 cell line DRIPc-seq rep 1 (GSM1720613) and rep 2 (GSM1720614), NT2 DRIP-seq rep 1 (GSM1720615) and rep 2 (GSM1720616) and NT2 DRIP-seq RNase A-treated control (GSM1720617) and NT2 DRIP-seq RNase H-treated control (GSM1720618). K562 cell line DRIP-seq (GSM1720619).

The R-loop mapping dataset in HEK293 and K562 cell lines via R-ChIP was downloaded from GEO accession GSE97072^69^. Narrow peaks for HEK293 and K562 were downloaded from UCSC session: http://genome.ucsc.edu/s/Jerry%20Chen/NarrowPeak. R-loop mapping datasets in HEK293 using CUT&RUN-based MapR or catalytically dead RNase H fused to FLAG tag (RHdcatCnR) were downloaded from GEO accession GSE120637^70^. MapR rep 1 (GSM3406747), MapR rep 2 (GSM3406749), MapR rep 3 (GSM3406753). RNase H-treated MapR controls rep 1 (GSM3406760) and rep 2 (GSM3406762), and RHdcatCnR rep1 (GSM3406755) and rep 2 (GSM3406757). DRIPc-seq in the K562 cell line treated with either control siRNA (siC) or siSMARCA4 (siBRG1) were downloaded from GEO accession GSE154631^44^. K562 siC DRIPc-seq rep 1 (GSM4676155), siSMARCA4 rep 1 (GSM4676156) and rep 2 (GSM4676157).

UCSC liftOver package^71^ was used to liftover the coordinates from the R-loop mapping datasets above from either hg19 or hg38 to CHM13-T2T using the hg19-chm13v2.over.chain.gz or hg38-chm13v2.over.chain.gz chain file, respectively.

Strand-specific mapping reads were sorted and merged using Bedtools (v 2.29.2) merge. For HEK293 MapR analysis, Bedtools (v 2.29.2) multiinter and merge functions were used to merge peaks that were called in at least 2 out of 3 replicates. For R-loop mapping datasets with 2 replicates, Bedtools (v 2.29.2) intersect and merge functions were used to merge peaks that were called in both replicates. For NT2 DRIP-seq with RNase H and RNase A-treated controls and HEK293 MapR with RNase H-treated controls, Bedtools (v 2.29.2) intersect was used to produce unique peaks that do not overlap with the control peaks.

### Additional datasets

EPDnew hg38 promoter annotations^72^, and SEdb2.0 hg38 hTERT-RPE1 typical and super enhancer annotations were downloaded (http://www.licpathway.net/sedb). DNAScent termination and initation sites for RPE1 were downloaded from https://zenodo.org/records/10827586^73^. LADs for RPE1 (RPE LMNB1 5kb bin LADs mean reps) were downloaded from 4Dnucleome^74^. The UCSC liftOver package was used to lift over the coordinates from these datasets from hg38 to CHM13-T2T using the hg38-chm13v2.over.chain.gz chain file. RPE1 histone mark ChIP-seq data, and its associated input data was downloaded from GSE175752^75^. RPE1 Ctrl fastq files across the cell cycle (G1, ES, LS, G2) were merged for downstream analysis. This dataset was analysed as above for CUT&RUN with a few exceptions including extracting uniquely mapping reads with Sambamba, using the parameters: view -h -t 6 -f bam -F “[XS] == null and not unmapped and not duplicate”. Also, as they have single-end reads rather than paired-end reads, the Picard tools step to remove corresponding mates following removing reads with 3 mismatches was no longer required. Bigwig files were generated with updated bamCoverage parameters, so without --maxFragmentLength, but instead with --extendReads 250. Significant peak calling was performed on uniquely mapping read bam files using MACS2 (v2.2.7.1) call peak as for CUT&RUN analysis above, but with input as control, and -f BAM.

### Intersection and comparative analyses

Bedtools (v2.29.2) intersect was used for intersecting two CUT&RUN peaksets for downstream analyses (e.g., to generate unique parental TOP2A peaks, unique ARID1A KO TOP2A peaks and shared TOP2A peaks from total parental TOP2A peaks and total ARID1A KO TOP2A peaks). These overlaps were visualised as proportional Venn diagrams on R (v4.4.2) using VennDiagram (v1.8.2)^76^ and exported as PDF or EMF using ggplot2 (v4.0.1) or devEMF (v4.5.1), respectively. Intersection of more than two peaksets was generated using Intervene (v0.6.5) venn^77^ and visualised on R (v4.4.2) using VennDiagram (v1.8.2). Relative distance plots were generated using bedtools reldist and mean of 200 instances of randomised shuffled peaks from bedtools shuffle was used as control. Overlap of multiple datasets simultaneously (Supplementary Table 1) was carried out using bedtools intersect, where the intersection window was extended by 10, 500, or 3,000 bp using bedtools slop option -b, and the enrichment of sample peaks over the mean of 200 instances of shuffled peaks was calculated.

Area under the curve (AUC) of the read coverage for TOP2A and IgG control bigwig files was generated using deeptools multiBigwigSummary, across genomic regions from the comparison bed files using –BED command.

Locations for TSS were extracted from TxDb annotation file from T2T-CHM13v2.0 reference genome using the GenomicFeatures package (v1.58.0)^78^ in R (v4.4.2). TSS positions were defined as the single-base 5’ end of each unique transcript. Files were exported as BED files using rtracklayer package (v1.66.0)^79^ and expanded 1kb on either side using bedtools slop.

Raw TOP2A AUC values for each region and replicate were background-corrected by subtracting the AUC of the matched IgG control values. The change in TOP2A occupancy (delta mean) was calculated per region as the difference between the mean IgG normalised TOP2A AUC values of ARID1A KO and parental replicates. The data was further analysed using limma (v3.62.2)^80^, where the IgG-subtracted values were arranged into regions x samples matrix and fitted with linear model with two-group design and parental samples as reference. Empirical Bayes variance moderation with an intensity dependent trend (eBayes, trend = = TRUE) was applied to account for the larger absolute variance of high-signal regions. The change in TOP2A occupancy per region was considered significant if the moderated t-test *p*-value ≤ 0.05 (nominal, not adjusted for multiple testing) and |delta mean| ≥ 1.5. These data were visualised using ggpot2 within tidyverse (v2.0.0) (Wickham et al., 2019, DOI: 10.21105/joss.01686) and patchwork (v1.3.2) (https://patchwork.data-imaginist.com/) as volcano plots of delta mean against -log10(p-value), with significance cut-offs of *p*-value ≤ 0.1 and |delta mean| ≥ 1.5. The averaged IgG-subtracted TOP2A occupancy across all regions were plotted as bar charts using GraphPad Prism (v11.0.2), where the significance between the ARID1A KO and parental values was analysed using two-way ANOVA with Šídák’s multiple comparisons test.

The relationship between TOP2A occupancy (at TSS or across gene bodies) with gene expression at matching genes was analysed by comparing the delta mean with RNA-seq log2 fold change (ARID1A KO versus parental) from DESeq2, as above. Where duplicates of a gene (e.g. alternative TSS) occurred within the TOP2A dataset, the region with the highest mean overall signal across all parental and ARID1A KO replicates was used, irrespective of the ARID1A KO vs parental comparison.

The significance thresholds were nominal *p*-value ≤ 0.05 & |delta mean| ≥ 1.5 for TOP2A CUT&RUN, and *p*-adj ≤ 0.05 & |log2FC| ≥ 0.2 for RNA-seq. These data were visualised as scatterplots using ggplot2 (v4.0.1) within tidyverse (v2.0.0) and ggrepel (v0.9.6) (https://ggrepel.slowkow.com/) and the association between the TOP2A occupancy and gene expression was assessed using Spearman’s rank correlation, across either all genes or genes with significant change in either assay, where p-values were calculated after 2,000 permutations and RNA-seq values were shuffled across the genes. Contingency table showing genes with gained, lost or maintained TOP2A occupancy and upregulated, downregulated or unchanged expression (based on the same cutoffs as above) was analysed using chi-square test for independence and when genes had significant change in both assays, the agreement of the direction was determined with Fisher’s exact test. Pathway analysis was performed on the genes with significantly higher expression and TSS TOP2A occupancy using ShinyGO (v8.6)^81^ with FDR cutoff 0.05 and pathway size 2 – 5,000.

Aggregated signal profiles of the mean bigwig files over genomic features were generated on R (v4.4.2) using EnrichedHeatmap (v1.36.0) (Gu et al., 2018), GenomicRanges (v.1.58.0)^78^, rtracklayer (v1.66.0), ggplot2 (v4.0.1). Where the number of peaks in the genomic feature BED file exceeded 100,000 regions, 100,000 regions were randomly sampled from the dataset. The mean signal was computed around the centre of the genomic feature with ± 5 kb window per region and plotted as distance from feature centre. Additionally, the aggregated signal was plotted across different peaks as a heatmap using Deeptools plotHeatmap and computeMatrix reference-point --sortUsing mean and clustered using k-means clustering, while –outFileSortedRegions was used to extract the BED file for the peaks at each cluster of the heatmap. Chromosome M was removed from all heatmaps due to high non-specific signal. The peak sets from the BED files from signal-based clustering of RAD21 (Fig. 7a) were used for intersection analysis with TOP2A, where the RAD21 was divided into maintained RAD21 (clusters 2 & 3), gained RAD21 (cluster 4) and lost RAD21 (cluster 5). Cluster 1 showed slightly lower signal in ARID1A KO cells than in parentals, so was not included in either maintained or lost RAD21 peak sets. ChIPSeeker R package (v1.42.1)^82^ was used to analyse the genomic distribution of the TOP2A CUT&RUN peaks.

Differential peak analysis of TOP2A peaks across all replicates was performed using DiffBind (v3.16.0) (https://bioconductor.org/packages/release/bioc/html/DiffBind.html). Peaks found in at least 3 out of 4 biological replicates were used for analysis using DESeq2, with a cut-off of false discovery rate (FDR) <0.25 for calling significantly differentially bound regions. Plot profiles were generated using the profileplyr (v1.22.0) and dba.plotProfile functions in DiffBind, plotting 2.5kb either side of the peak (distanceAround=2500).

### Fiber-sequencing

For Fiber-sequencing, 2 × 10^6^ cells were washed with 1x PBS and suspended in buffer containing 0.05% NP-40 for 10 minutes at 4°C. Extracted nuclei were pelleted by centrifugation for 5 minutes at 600 *x g*, 4°C. 1 × 10^6^ nuclei were labelled with 1X CUTANA™ Hia5 enzyme (EpiCypher) and 0.8mM S-adenosyl-methionine (SAM, New England Biolabs) for 10 minutes at 25°C. The reaction was stopped with 1% SDS and genomic DNA (gDNA) extraction was performed using the Monarch Spin gDNA kit (New England Biolabs) according to the manufacturer’s protocol. PacBio DNA SMRTbell library preparation and HiFi sequencing was performed by Novogene Corporation Ltd. Each library was sequenced at 40X genome depth (120GB reads/sample) on a PacBio Revio using SPRQ chemistry.

#### Fiber-sequencing analysis

6mA base calls were made on the Revio instrument using the Jasmine algorithm. Fibertools^83^ was used infer nucleosome positions and annotate methyltransferase-sensitive patches (MSPs) from unaligned bam files. Bam files were then aligned to the T2T chm13v2.0 genome using Pbmm2 (1.17.0). VCF files were prepared to allow for phasing using the following packages; deepvariant (1.9.0)^84^, pbsv (2.11.0) and trgt (4.0.0). BCFtools/1.11 and SAMtools/1.11 were used to sort and index vcf and bam files, respectively. FIRE^36^ analysis was carried out using fibertools-rs (0.6.0) to extract FIRE peaks of accessible regions. Fiberseq-qc (https://github.com/fiberseq/fiberseq-qc) QC was used to confirm optimal methylation rates and autocorrelation curve profiles were present.

### Nucleosome occupancy analysis

Fibertools was used to extract nucleosome locations as a bed file, using ft extract --nuc, with --allow1bpOverlap, then these were converted to bigBed format using UCSC bedToBigBed command, for long-term storage. The bigBed files were temporarily converted to a bed12 format using UCSC bigBedToBed command, and a unique identifier was added to the fiber name to prevent split alignment to different parts of the genome from affecting the analysis, creating a unique.bed12 file. Bedtools intersect was used to identify the fibers that intersected with each group of sites of interest, for example ARID1A CUT&RUN peaks, using the -wa and -wb options, to create a fiber.bed file.

Expanded nucleosome bed6 files with each row as a nucleosome location were made using bedtools bed12tobed6 command on the unique.bed12 files. Nucleosome bed6 files and fiber.bed files were split by chromosome in temporary files for subsequent analysis, using an awk script, and a custom python script used to calculate nucleosome occupancy. Briefly, every nucleosome position was converted into coordinates relative to the site of interest. Then a base-by-base occupancy profile was generated 1.5kb up- and down-stream of the centre of the site of interest, which was then converted to a binary profile of either occupied or not occupied. Running totals were calculated to get the fraction of fibers occupied by nucleosomes at each position. Outputs for each individual chromosome were then merged using a custom python script. Per-base fraction of nucleosome occupancy plots were generated with R using ggplot to plot the mean coverage per position as a line plot.

A separate custom python script was then used to calculate the same as above, but within a 500bp window up- and down-stream of the centre of the site of interest. Then, the fraction occupied at each site was calculated by taking a sum of the binary profiles from above to get the number of bp occupied, and this was divided by the total length. Outputs for each individual chromosome were then merged using a custom shell script. Sites, which had either very low (<10) or very high fiber coverage (>100) were filtered out in R using dplyr filter. Dplyr summarise was used to calculate the mean fraction occupied of fibers at each site, in the parental and ARID1A-KO separately. The delta mean (ARID1A-KO – Par) fraction nucleosome occupancy was calculated at each site. A wilcox test was used to calculate the p-value, comparing parental and ARID1A-KO fraction occupancy at each site, followed by BH-adjustment to calculate false discovery rate (FDR). Delta mean versus FDR was plotted as a volcano plot using ggplot.

The above python script was also used to calculate the fraction occupied by nucleosomes, within 500bp bins of chromosome 1. Bins were created using a custom awk script, then split into subset bed files for calculating fraction occupied as above but +/- 250bp either side of the centre of the bin (so the total size of each 500bp bin), then subset files were merged back together for downstream processing. Fibres with missing values were excluded and only bins with 10 – 100 fibres in each cell line were retained. At each bin, the mean fraction occupied was calculated as the delta mean (ARID1A KO – parental) across all bins overlapping a specific feature. Per-fibre occupancy data was compared between parental and ARID1A KO samples with two-sided Wilcoxon rank-sum test (normal approximation with tie and continuity corrections). P-values were corrected for multiple testing with Benjamini-Hochberg method.

Change in occupancy at specific genomic features was analysed by extending the feature peaks by 10, 500 or 3,000 bp on both sides and identifying bins overlapping with the features by at least 1 bp using bedtools intersect. The delta mean of nucleosome occupancy was calculated for each bin overlapping the features, alongside the percentage of bins with significantly higher (delta mean > 0.05) or lower (delta mean < -0.05) occupancy at FDR < 0.05. The background change in nucleosome occupancy was calculated at feature peaks whose coordinates were randomly shuffled with bedtools shuffle (-chrom -noOverlapping) 200 times. Fold-enrichment over the background was calculated as percentage of observed significant bins divided by mean percentage of the shuffled bins. Background normalised delta mean was calculated by subtracting the delta mean across shuffled peaks from the delta mean of the observed peak set and was plotted as bar chart on GraphPad Prism (v11.0.2).

### Software and statistical analysis

The number of biological replicates for each experiment are indicated in the figure legend alongside the statistical analyses performed when at least 3 biological replicates were available. Figures were generated using Inkscape (v.1.4.4) and some schematics were generated using BioRender.com (Fig. 1h, 2a,c,g-i, 3f-g, 4i-v, 5b,f,i-l, 6e-g, k-m, 7i-k,o, 8, Supplementary Fig. 4a, 7f-h).

Claude Opus (v.5.5) (Anthropic) was used edit and generate code for data analysis and visualisation but was not used to generate or edit data directly. The AI-generated code was reviewed by a bioinformatician.

## DATA AVAILABILITY

RNA-seq, ATAC-seq, and ARID1A, RAD21, and CTCF CUT&RUN associated with this manuscript is available as part of the GEO SuperSeries under the accession number GSE301318 (https://www.ncbi.nlm.nih.gov/geo/). The TOP2A CUT&RUN data is available at GEO under the accession number GSE356187. Mass spectrometry for the whole cell and chromatin-bound proteomes from the isogenic ARID1A proficient and deficient clones are available via the PRIDE repository with accession numbers PXD063556 and PXD087393 (https://www.ebi.ac.uk/pride/). Fiber-seq data is available at the EMBL-EBI European Nucleotide (ENA) repository under the accession number PRJEB129154 (https://www.ebi.ac.uk/ena/). Cell lines generated within the Downs lab have been made available at CancerTools.org.

## CODE AVAILABILITY

Custom code will be available on Github Gist upon publication at https://github.com/Downs-Lab/ARID1A_TOP2A.

## ACKNOWLEDGEMENTS

We thank the Institute of Cancer Research Light Microscopy, Flow Cytometry, and Scientific Computing core facilities for support. We also thank members of the Downs lab for feedback and discussion.

## CONTRIBUTIONS

E.A.H. and J.A.D. conceived of the study, E.A.H., A.H., K.A.L. and J.A.D. designed experiments, E.A.H., K.A.L., Z.K. performed experiments, E.A.H. and A.H. performed data analysis, A.R. and M.S. created models and provided resources, B.V., C.F., J.A. and M-C.K. provided resources and supported data analysis, A.L., J.S.C., M.S., and J.A.D. acquired funding and supervised, E.A.H. and J.A.D. wrote the manuscript with input from A.H. and K.A.L. All authors contributed to review and editing.

