## Supplementary Information for "ARID1A loss reshapes nucleosome occupancy to redistribute TOP2A and modulate etoposide sensitivity"

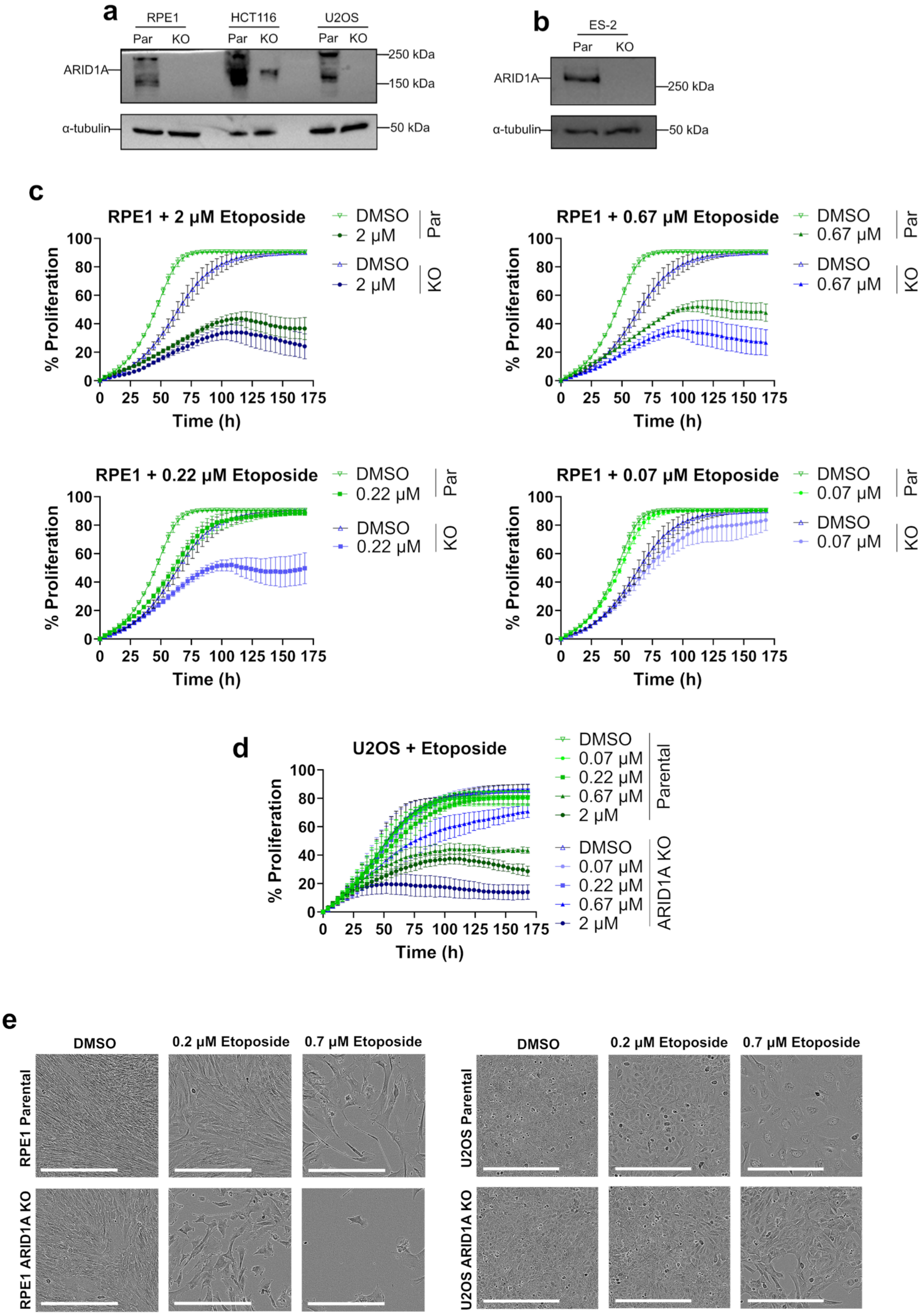



**Supplementary Fig. 1: ARID1A loss affects sensitivity to etoposide.** **a**,**b** Western blot analysis from whole cell lysates from parental and ARID1A KO in RPE1, HCT116 and U2OS (a), ES-2 (b) cell lines, using anti-ARID1A and α -tubulin as loading control. **c**,**d** Etoposide sensitivity measured using phase-contrast Incucyte imaging in RPE1 (c) and U2OS (d) cell lines, $n = 3$ with 0 h background subtracted. **e** Representative phase contrast images, where the white scale bar corresponds to 400 μm.

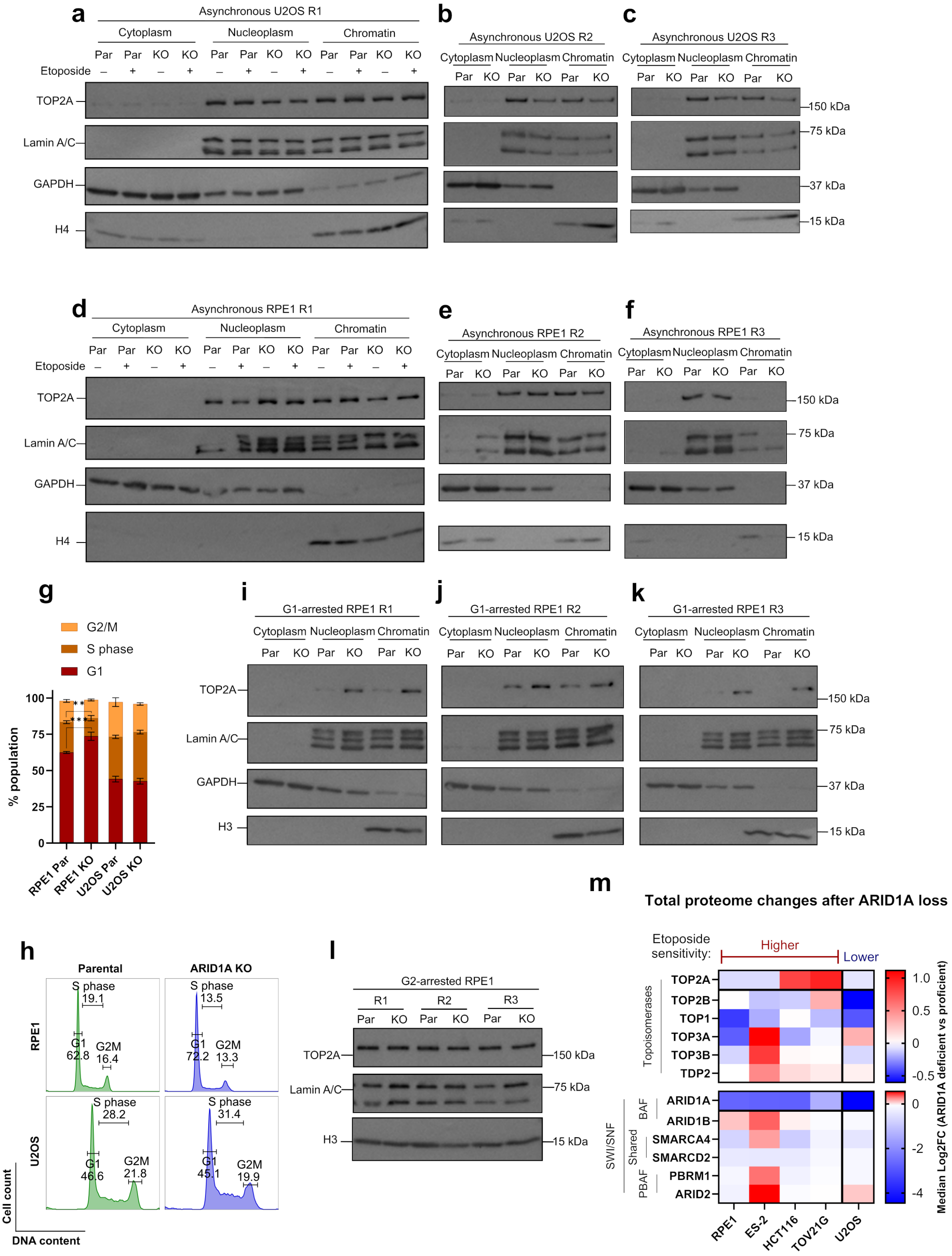

a
Asynchronous U2OS R1
Cytoplasm Nucleoplasm Chromatin
Par Par KO KO Par Par KO KO Par Par KO KO
Etoposide – + – + – + – + – + – +
TOP2A
Lamin A/C
GAPDH
H4
b
Asynchronous U2OS R2
Cytoplasm Nucleoplasm Chromatin
Par KO Par KO Par KO
c
Asynchronous U2OS R3
Cytoplasm Nucleoplasm Chromatin
Par KO Par KO Par KO
150 kDa
75 kDa
37 kDa
15 kDa
d
Asynchronous RPE1 R1
Cytoplasm Nucleoplasm Chromatin
Par Par KO KO Par Par KO KO Par Par KO KO
Etoposide – + – + – + – + – + – +
TOP2A
Lamin A/C
GAPDH
H4
e
Asynchronous RPE1 R2
Cytoplasm Nucleoplasm Chromatin
Par KO Par KO Par KO
f
Asynchronous RPE1 R3
Cytoplasm Nucleoplasm Chromatin
Par KO Par KO Par KO
150 kDa
75 kDa
37 kDa
15 kDa
g
G2/M
S phase
G1
% population
100
75
50
25
0
**
***
RPE1 Par
RPE1 KO
U2OS Par
U2OS KO
h
Parental
ARID1A KO
RPE1
S phase 19.1
G1 62.8
G2M 16.4
S phase 13.5
G1 72.2
G2M 13.3
U2OS
S phase 28.2
G1 46.6
G2M 21.8
S phase 31.4
G1 45.1
G2M 19.9
Cell count
DNA content
i
G1-arrested RPE1 R1
Cytoplasm Nucleoplasm Chromatin
Par KO Par KO Par KO
TOP2A
Lamin A/C
GAPDH
H3
j
G1-arrested RPE1 R2
Cytoplasm Nucleoplasm Chromatin
Par KO Par KO Par KO
k
G1-arrested RPE1 R3
Cytoplasm Nucleoplasm Chromatin
Par KO Par KO Par KO
150 kDa
75 kDa
37 kDa
15 kDa
l
G2-arrested RPE1
R1 R2 R3
Par KO Par KO Par KO
TOP2A
Lamin A/C
H3
150 kDa
75 kDa
15 kDa
m
Total proteome changes after ARID1A loss
Etoposide sensitivity:
Higher
Lower
Topoisomerases
TOP2A
TOP2B
TOP1
TOP3A
TOP3B
TDP2
SWI/SNF
BAF
Shared
PBAF
ARID1A
ARID1B
SMARCA4
SMARCD2
PBRM1
ARID2
RPE1
ES-2
HCT116
TOV21G
U2OS
1.0
0.5
0
-0.5
0
-2
-4
Median Log2FC (ARID1A deficient vs proficient)

**Supplementary Fig. 2: Analysis of TOP2A abundance in subcellular fractions via Western blotting and in whole cell proteomics.** **a–f,i–l** Western blot of TOP2A in subcellular fractions enriched for cytoplasmic, nucleoplasmic and chromatin-bound proteins from parental and ARID1A KO U2OS (a–c) and RPE1 (d–f,i–l) and cell lines. GAPDH and lamin A/C were used as controls for cytoplasmic and nucleoplasmic fractions, respectively, H4 (a–f) or H3 (i–l) were used as loading controls for chromatin-bound fraction. **a**,**d** Cells were treated with either DMSO or 5 µM etoposide for 1h before harvesting. **i–k** Cells were arrested at G1 by treating with 1 µM palbociclib for 18h before harvesting. **g**,**h** Cell cycle distribution shown as % of total population for G1, S and G2/M phases in RPE1 and U2OS parental and ARID1A KO cell lines measured using propidium iodide incorporation with flow cytometry. $n = 3$, mean ± SEM, data were analysed with 2-way ANOVA with Tukey’s multiple comparisons test, $***p < 0.001$, $**p < 0.01$. **h** Representative cell cycle profiles showing DNA content measured with propidium iodide incorporation (x-axis) and cell count (y-axis) in RPE1 and U2OS parental and ARID1A KO cell lines, with gating showing the % of total population in G1, S and G2/M phases. **l** Chromatin fractions from RPE1 cells that were arrested in G2 by treating with 9 µM RO-336 for 19 h. **m** Median log2 fold-change (Log2FC) of protein abundance from whole cell extracts of ARID1A deficient versus proficient cells of the isogenic cell lines detected using LC-MS, with the effect of ARID1A loss on etoposide sensitivity highlighted above. TOV21G parental cell abundances are compared to ARID1A re-expressing clones. RPE1, ES-2, HCT116 and U2OS are $n = 2$, TOV21G are $n = 4$.

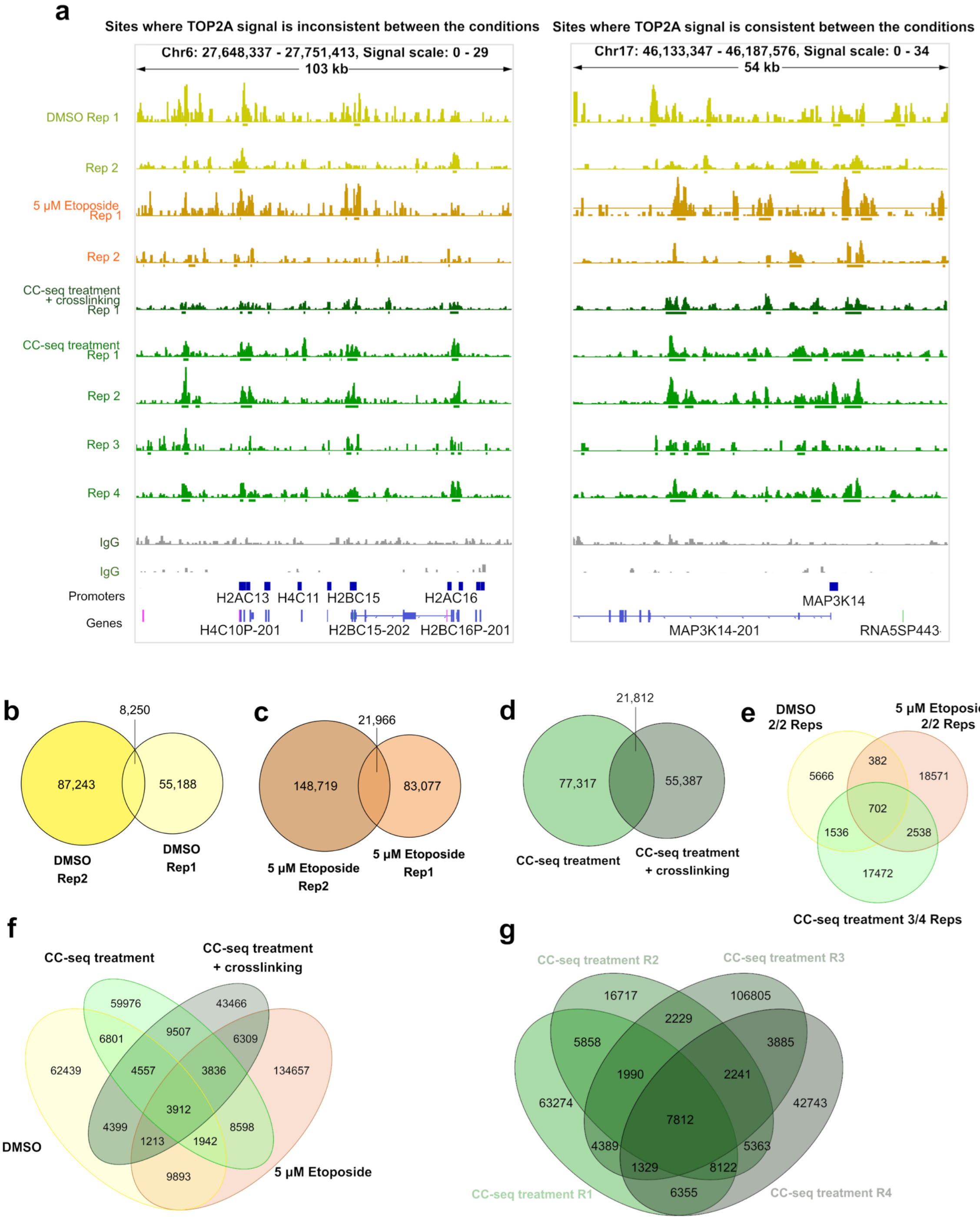



**Supplementary Fig. 3: Enriching for trapped catalytically active TOP2A improves CUT&RUN TOP2A mapping reproducibility.** **a** Representative genome tracks in RPE1 cells showing read coverage for TOP2A CUT&RUN sequencing and corresponding peaks where signal is higher than in respective IgG controls. TOP2A mapping from DMSO-treated (yellow), 5 µM etoposide-treated (orange), enriched for catalytically active TOP2A based on CC-seq methods with (dark green) and without (light green) protein crosslinking with PFA are shown. IgG controls are in grey. **b**,**c**,**e** Venn diagrams showing TOP2A peaks between two replicate experiments for DMSO-treated (b) and etoposide-treated (c) samples and between CC-seq drug-treated samples with or without PFA crosslinking from the same experiment. **e** Venn diagram of the consensus TOP2A peaks from the indicated number of replicates of each condition. **f** Venn diagram showing significantly enriched TOP2A peaks between different conditions within the same experiment, $n = 1$. **g** Venn diagram showing the overlap between the four biological replicates for the CC-seq without crosslinking treatment.

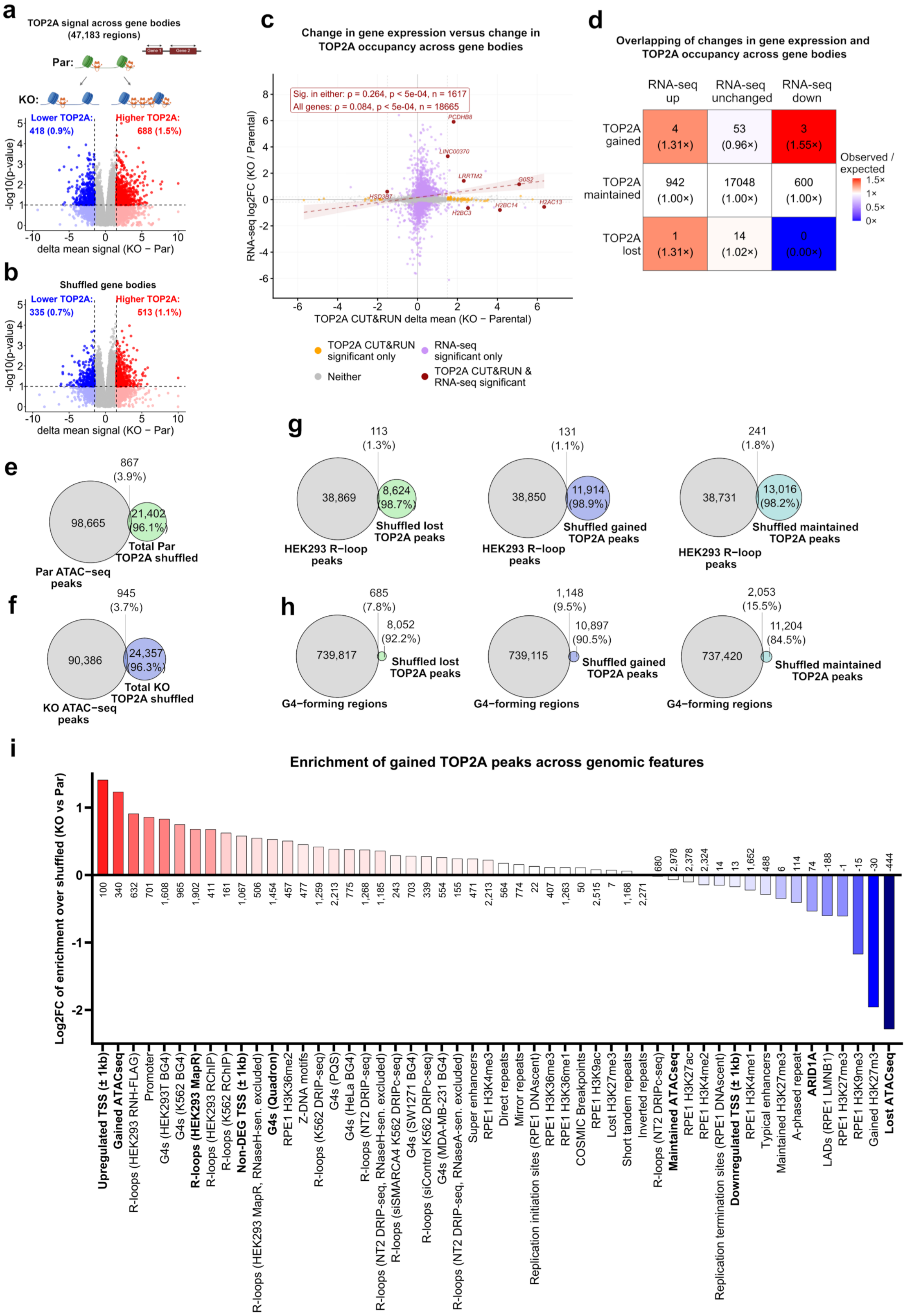

a
TOP2A signal across gene bodies (47,183 regions)
Gene 1
Gene 2
Par:
KO:
Lower TOP2A: 418 (0.9%)
Higher TOP2A: 688 (1.5%)
-log10(p-value)
0 1 2 3 4 5
-10 -5 0 5 10
delta mean signal (KO − Par)
b
Shuffled gene bodies
Lower TOP2A: 335 (0.7%)
Higher TOP2A: 513 (1.1%)
-log10(p-value)
0 1 2 3 4 5
-10 -5 0 5 10
delta mean signal (KO − Par)
c
Change in gene expression versus change in TOP2A occupancy across gene bodies
Sig. in either: ρ = 0.264, p < 5e-04, n = 1617
All genes: ρ = 0.084, p < 5e-04, n = 18665
PCDHB8
LINC00370
LRRTM2
G0S2
HSD3B7
H2BC3
H2BC14
H2AC13
RNA-seq log2FC (KO / Parental)
8 6 4 2 0 -2 -4 -6
-6 -4 -2 0 2 4 6
TOP2A CUT&RUN delta mean (KO − Parental)
TOP2A CUT&RUN significant only
RNA-seq significant only
Neither
TOP2A CUT&RUN & RNA-seq significant
d
Overlapping of changes in gene expression and TOP2A occupancy across gene bodies
RNA-seq up
RNA-seq unchanged
RNA-seq down
TOP2A gained: 4 (1.31×) | 53 (0.96×) | 3 (1.55×)
TOP2A maintained: 942 (1.00×) | 17048 (1.00×) | 600 (1.00×)
TOP2A lost: 1 (1.31×) | 14 (1.02×) | 0 (0.00×)
Observed / expected
1.5×
1×
0.5×
0×
e
867 (3.9%)
98,665
21,402 (96.1%)
Total Par TOP2A shuffled
Par ATAC−seq peaks
f
945 (3.7%)
90,386
24,357 (96.3%)
Total KO TOP2A shuffled
KO ATAC−seq peaks
g
113 (1.3%)
38,869
8,624 (98.7%)
Shuffled lost TOP2A peaks
HEK293 R−loop peaks
131 (1.1%)
38,850
11,914 (98.9%)
Shuffled gained TOP2A peaks
HEK293 R−loop peaks
241 (1.8%)
38,731
13,016 (98.2%)
Shuffled maintained TOP2A peaks
HEK293 R−loop peaks
h
685 (7.8%)
739,817
8,052 (92.2%)
Shuffled lost TOP2A peaks
G4−forming regions
1,148 (9.5%)
739,115
10,897 (90.5%)
Shuffled gained TOP2A peaks
G4−forming regions
2,053 (15.5%)
737,420
11,204 (84.5%)
Shuffled maintained TOP2A peaks
G4−forming regions
i
Enrichment of gained TOP2A peaks across genomic features
Log2FC of enrichment over shuffled (KO vs Par)
1 0 -1 -2
Upregulated TSS (± 1kb) 100
Gained ATACseq 340
R-loops (HEK293 RNH-FLAG) 632
Promoter 701
G4s (HEK293T BG4) 1,608
G4s (K562 BG4) 965
R-loops (HEK293 MapR) 1,902
R-loops (HEK293 RChIP) 411
R-loops (K562 RChIP) 161
Non-DEG TSS (± 1kb) 1,067
R-loops (HEK293 MapR, RNaseH-sen. excluded) 506
G4s (Quadron) 1,454
RPE1 H3K36me2 457
Z-DNA motifs 477
R-loops (K562 DRIP-seq) 1,259
G4s (PQS) 2,213
G4s (HeLa BG4) 775
R-loops (NT2 DRIP-seq) 1,268
R-loops (NT2 DRIP-seq, RNaseH-sen. excluded) 1,185
R-loops (siSMARCA4 K562 DRIPc-seq) 243
G4s (SW1271 BG4) 703
R-loops (siControl K562 DRIPc-seq) 339
G4s (MDA-MB-231 BG4) 554
R-loops (NT2 DRIP-seq, RNaseA-sen. excluded) 155
Super enhancers 471
RPE1 H3K4me3 2,213
Direct repeats 564
Mirror repeats 774
Replication initiation sites (RPE1 DNAscent) 22
RPE1 H3K36me3 407
RPE1 H3K36me1 1,263
COSMIC Breakpoints 50
RPE1 H3K9ac 2,515
Lost H3K27me3 7
Short tandem repeats 1,168
Inverted repeats 2,271
R-loops (NT2 DRIPc-seq) 680
Maintained ATACseq 2,978
RPE1 H3K27ac 2,378
RPE1 H3K4me2 2,324
Replication termination sites (RPE1 DNAscent) 14
Downregulated TSS (± 1kb) 13
RPE1 H3K4me1 1,652
Typical enhancers 488
Maintained H3K27me3 6
A-phased repeat 114
ARID1A 74
LADs (RPE1 LMNB1) -188
RPE1 H3K27me3 -1
RPE1 H3K9me3 -15
Gained H3K27m3 -30
Lost ATACseq -444

**Supplementary Fig. 4: Intersection of TOP2A CUT&RUN mapping data with genomic features.** **a**, **b** Volcano plots showing the TOP2A signal area under the curve (AUC) normalised to IgG control at gene bodies from TxDb (a) or at respective shuffled coordinates (b), showing delta mean and -log10 of p-value (-log10(*p*-value) of TOP2A signal in ARID1A KO versus parental RPE1 cells. Significantly altered sites (delta mean $< -1.5$ or $> 1.5$, p-value $< 0.1$) are coloured in blue for lower and red for higher TOP2A binding, with number of sites shown on top. **c** Scatterplot showing the log2 fold-change (FC) of RNA-seq mRNA abundance against delta mean TOP2A CUT&RUN signal (AUC) in ARID1A KO versus parental cells across gene bodies. The orange, pink and red dots depict genes that are significantly changed in TOP2A CUT&RUN only, RNA-seq only or in both datasets, respectively. The vertical and horizontal dashed grey lines show the significance cutoffs for TOP2A CUT&RUN ($p < 0.05$ & |Log2FC (ARID1A KO vs Parental)| $> 1.5$) and RNA-seq (*p*-adj $< 0.05$ & |Log2FC (ARID1A KO vs Parental)| $> 0.2$), respectively. The dashed red line shows Spearman correlation for the genes that were significant in either datasets, with 95% CI, and the red box shows the respective correlation coefficient, *p*-value and number of genes. TOP2A CUT&RUN data are $n = 4$ and RNA-seq are $n = 3$ for parental and $n = 2$ for two ARID1A KO clones pooled together. **d** Contingency table showing the number of genes in each data set and, in brackets, the ratio of observed to expected counts. Independence of the classifications was tested with chi-squared test ($\chi^2 = 1.52$, df = 4, p = 0.823) and the direction of change in both assays was tested using Fisher’s exact test (odds ratio = 0, p = 1), where 4 out of 8 genes changed in the same direction **e – h** Versions of the Venn diagrams from Fig. 4 with shuffled TOP2A peaks. **i** Bar chart showing the log2FC (ARID1A KO vs parental) of fold-enrichment of TOP2A peaks over the shuffled controls at different genomic locations. The numbers below bars reflects the difference in peaks intersecting with the feature between KO and Par. The features studied in more detail are highlighted in bold

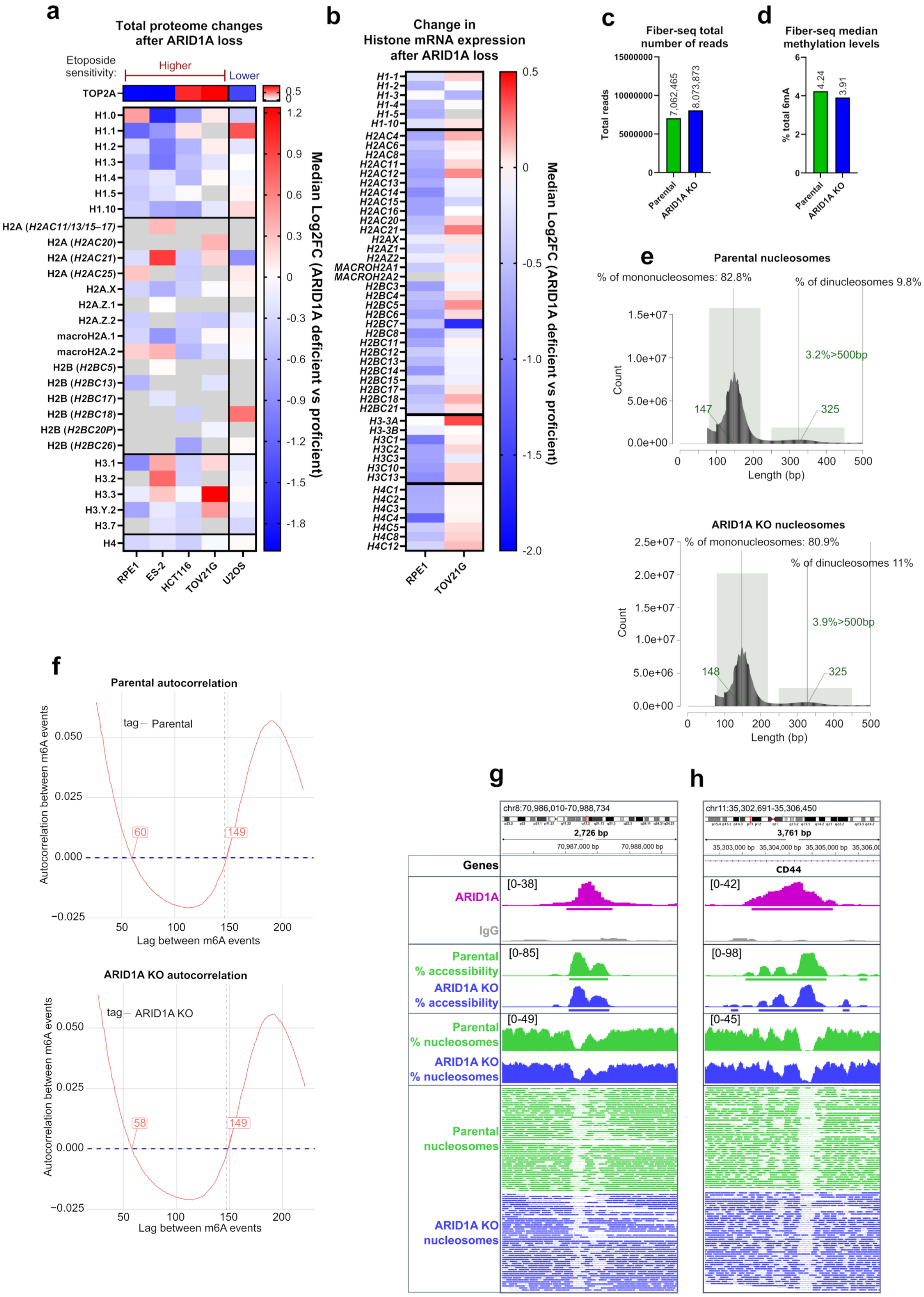

a
Total proteome changes after ARID1A loss
Etoposide sensitivity:
Higher
Lower
TOP2A
0.5
0
H1.0
H1.1
H1.2
H1.3
H1.4
H1.5
H1.10
H2A (H2AC11/13/15–17)
H2A (H2AC20)
H2A (H2AC21)
H2A (H2AC25)
H2A.X
H2A.Z.1
H2A.Z.2
macroH2A.1
macroH2A.2
H2B (H2BC5)
H2B (H2BC13)
H2B (H2BC17)
H2B (H2BC18)
H2B (H2BC20P)
H2B (H2BC26)
H3.1
H3.2
H3.3
H3.Y.2
H3.7
H4
RPE1
ES-2
HCT116
TOV21G
U2OS
1.2
0.9
0.6
0.3
0
-0.3
-0.6
-0.9
-1.2
-1.5
-1.8
Median Log2FC (ARID1A deficient vs proficient)
b
Change in Histone mRNA expression after ARID1A loss
H1-1
H1-2
H1-3
H1-4
H1-5
H1-10
H2AC4
H2AC6
H2AC8
H2AC11
H2AC12
H2AC13
H2AC14
H2AC15
H2AC16
H2AC20
H2AC21
H2AX
H2AZ1
H2AZ2
MACROH2A1
MACROH2A2
H2BC3
H2BC4
H2BC5
H2BC6
H2BC7
H2BC8
H2BC11
H2BC12
H2BC13
H2BC14
H2BC15
H2BC17
H2BC18
H2BC21
H3-3A
H3-3B
H3C1
H3C2
H3C3
H3C10
H3C13
H4C1
H4C2
H4C3
H4C4
H4C5
H4C8
H4C12
RPE1
TOV21G
0.5
0
-0.5
-1.0
-1.5
-2.0
Median Log2FC (ARID1A deficient vs proficient)
c
Fiber-seq total number of reads
Total reads
15000000
10000000
5000000
0
7,062,465
8,073,873
Parental
ARID1A KO
d
Fiber-seq median methylation levels
% total 6mA
6
4
2
0
4.24
3.91
Parental
ARID1A KO
e
Parental nucleosomes
% of mononucleosomes: 82.8%
% of dinucleosomes 9.8%
3.2%>500bp
147
325
Count
1.5e+07
1.0e+07
5.0e+06
0.0e+00
0 100 200 300 400 500
Length (bp)
ARID1A KO nucleosomes
% of mononucleosomes: 80.9%
% of dinucleosomes 11%
3.9%>500bp
148
325
Count
2.5e+07
2.0e+07
1.5e+07
1.0e+07
5.0e+06
0.0e+00
0 100 200 300 400 500
Length (bp)
f
Parental autocorrelation
tag – Parental
Autocorrelation between m6A events
0.050
0.025
0.000
−0.025
60
149
50 100 150 200
Lag between m6A events
ARID1A KO autocorrelation
tag – ARID1A KO
Autocorrelation between m6A events
0.050
0.025
0.000
−0.025
58
149
50 100 150 200
Lag between m6A events
g
chr8:70,986,010-70,988,734
p23.2 p22 p21.1 p11.23 q11.22 q13.2 q21.13 q21.3 q22.3 q24.11 q24.21 q24.23
2,726 bp
70,987,000 bp
70,988,000 bp
Genes
ARID1A
[0-38]
IgG
Parental % accessibility
[0-85]
ARID1A KO % accessibility
Parental % nucleosomes
[0-49]
ARID1A KO % nucleosomes
Parental nucleosomes
ARID1A KO nucleosomes
h
chr11:35,302,691-35,306,450
p15.4 p15.2 p14.3 p13 p12 q11 q13.2 q13.5 q14.2 q21 q22.2 q23.3 q24.2
3,761 bp
35,303,000 bp
35,304,000 bp
35,305,000 bp
35,306,00
CD44
[0-42]
[0-98]
[0-45]

**Supplementary Fig. 5: Increase in histone incorporation after ARID1A loss is not reflected on total proteome or RNA-seq levels. Fiber-seq can accurately predict the difference between nucleosome occupancy in parental versus ARID1A KO RPE1 cells a** Median log2 fold-change (Log2FC) of protein abundance from whole cell extracts of ARID1A deficient versus proficient cells of the isogenic cell lines detected using LC-MS, with the effect of ARID1A loss on etoposide sensitivity highlighted above. Proteins not detected in the dataset are shown in grey. TOV21G parental cell abundances are compared to ARID1A re-expressing clones. RPE1, ES-2, HCT116 and U2OS are $n = 2$, TOV21G are $n = 4$. **b** Median Log2FC of the change in mRNA abundance from RPE1 and TOV21G ARID1A deficient versus proficient cells detected using RNA-seq ($n = 3$ for RPE1 parental and $n = 2$ for two ARID1A KO clones pooled together, and TOV21G parentals are $n = 3$ with $n = 2$ for the two ARID1A re-expression clones pooled together). **c – f** Fiber-seq validation metrics for parental and ARID1A KO samples, including bar plots with total number of Fiber-seq reads (c) and the median percentage 6mA per read (d), histograms with inferred nucleosome footprint, where the percentage of mononucleosomes and dinucleosomes are indicated (e) and autocorrelation plots showing the relationship of 6mA labelling according to current bases position, with two x-intercepts of ~60bp for linker length and ~147bp for nucleosome length (f). **g**, **h** Representative genome tracks intersecting nucleosomes from individual fibres, % accessibility and % nucleosome coverage with TOP2A CUT&RUN mapping, where RPE1 parental data in green and ARID1A KO data in blue. ARID1A (purple) was mapped in parental cells.

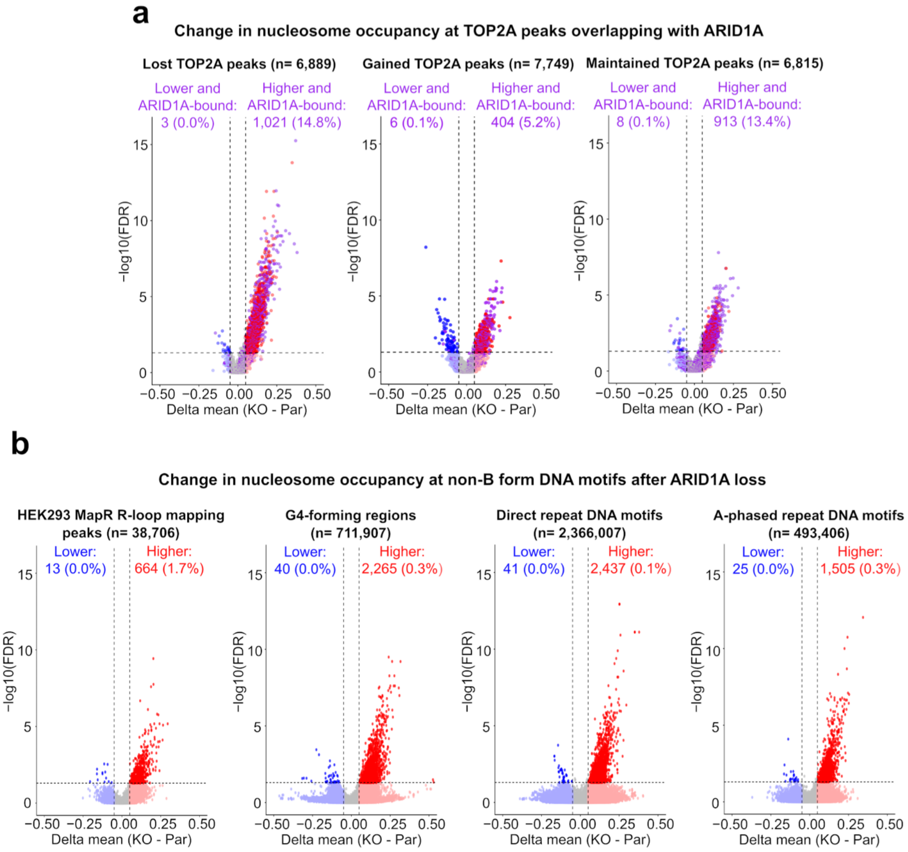


**Supplementary Fig. 6: Nucleosome occupancy change at different genomic features after ARID1A loss.** **a** Volcano plots showing delta mean and -log10 of false discovery rate (-log10(*FDR*)) of nucleosome occupancy in ARID1A KO versus parental RPE1 cells within +/- 500 bp of the centre of TOP2A peaks altered by ARID1A loss. Significantly altered sites (delta mean < -0.05 or > 0.05, p-value < 0.1) are coloured in blue for lower and red for higher nucleosome occupancy and the sites significant sites that were also bound by ARID1A are highlighted in purple, with number of sites shown on top. **b** Volcano plots showing delta mean and -log10 of false discovery rate (-log10(*FDR*)) of nucleosome occupancy in ARID1A KO versus parental RPE1 cells within +/- 500 bp from R-loops mapped using MapR in HEK293 cells, predicted G4-forming regions, direct repeat motifs or A-phased repeat motifs.

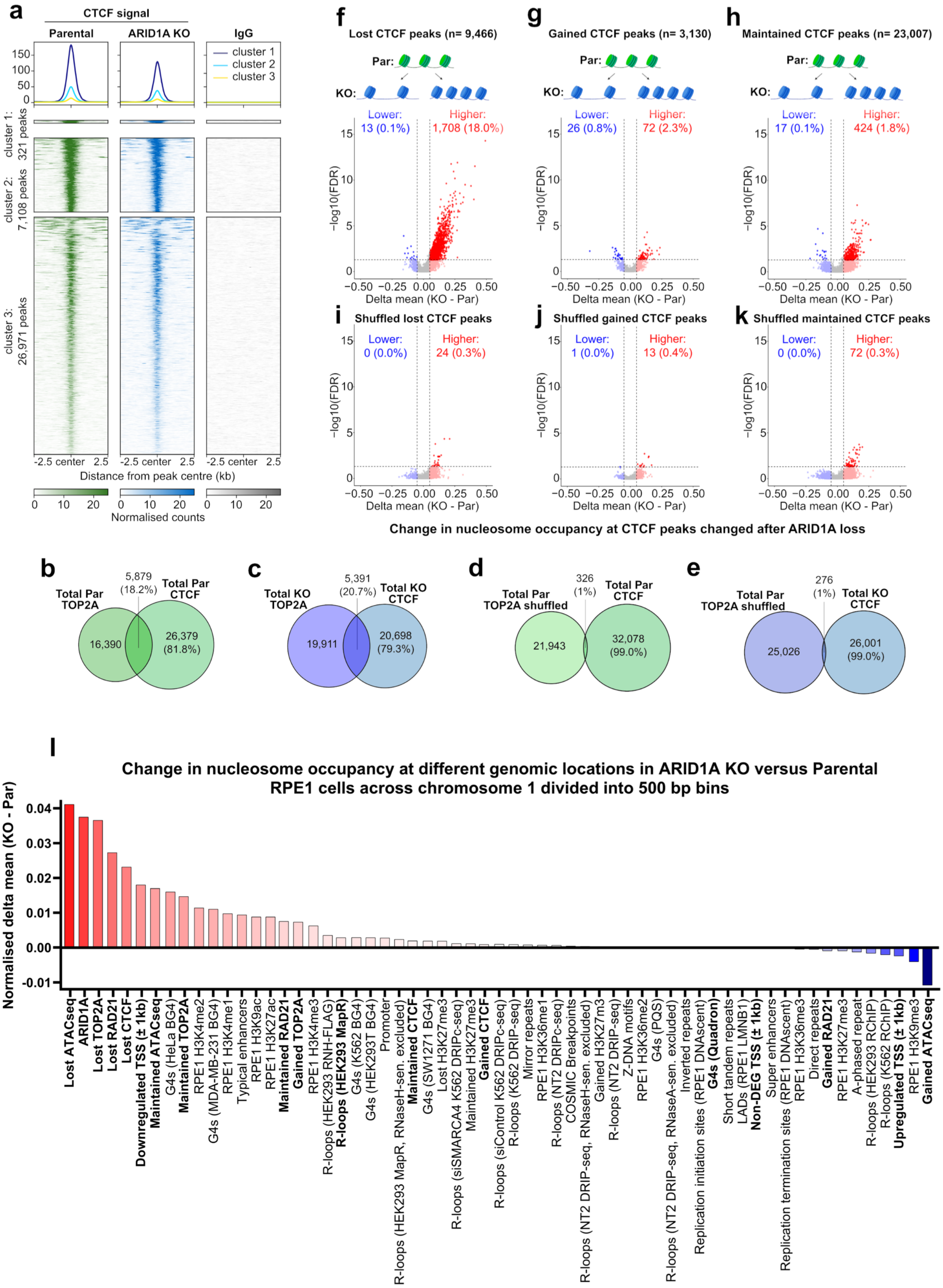

a
CTCF signal
Parental
ARID1A KO
IgG
150
100
50
0
cluster 1
cluster 2
cluster 3
cluster 1: 321 peaks
cluster 2: 7,108 peaks
cluster 3: 26,971 peaks
-2.5 center 2.5
-2.5 center 2.5
-2.5 center 2.5
Distance from peak centre (kb)
0 10 20
0 10 20
0 10 20
Normalised counts
b
Total Par TOP2A
5,879 (18.2%)
Total Par CTCF
16,390
26,379 (81.8%)
c
Total KO TOP2A
5,391 (20.7%)
Total KO CTCF
19,911
20,698 (79.3%)
d
Total Par TOP2A shuffled
326 (1%)
Total Par CTCF
21,943
32,078 (99.0%)
e
Total Par TOP2A shuffled
276 (1%)
Total KO CTCF
25,026
26,001 (99.0%)
f
Lost CTCF peaks (n= 9,466)
Par:
KO:
Lower: 13 (0.1%)
Higher: 1,708 (18.0%)
−log10(FDR)
15
10
5
0
−0.50 −0.25 0.00 0.25 0.50
Delta mean (KO - Par)
g
Gained CTCF peaks (n= 3,130)
Par:
KO:
Lower: 26 (0.8%)
Higher: 72 (2.3%)
−log10(FDR)
15
10
5
0
−0.50 −0.25 0.00 0.25 0.50
Delta mean (KO - Par)
h
Maintained CTCF peaks (n= 23,007)
Par:
KO:
Lower: 17 (0.1%)
Higher: 424 (1.8%)
−log10(FDR)
15
10
5
0
−0.50 −0.25 0.00 0.25 0.50
Delta mean (KO - Par)
i
Shuffled lost CTCF peaks
Lower: 0 (0.0%)
Higher: 24 (0.3%)
−log10(FDR)
15
10
5
0
−0.50 −0.25 0.00 0.25 0.50
Delta mean (KO - Par)
j
Shuffled gained CTCF peaks
Lower: 1 (0.0%)
Higher: 13 (0.4%)
−log10(FDR)
15
10
5
0
−0.50 −0.25 0.00 0.25 0.50
Delta mean (KO - Par)
k
Shuffled maintained CTCF peaks
Lower: 0 (0.0%)
Higher: 72 (0.3%)
−log10(FDR)
15
10
5
0
−0.50 −0.25 0.00 0.25 0.50
Delta mean (KO - Par)
Change in nucleosome occupancy at CTCF peaks changed after ARID1A loss
l
Change in nucleosome occupancy at different genomic locations in ARID1A KO versus Parental RPE1 cells across chromosome 1 divided into 500 bp bins
Normalised delta mean (KO - Par)
0.04
0.03
0.02
0.01
0.00
-0.01
Lost ATACseq
ARID1A
Lost TOP2A
Lost RAD21
Lost CTCF
Downregulated TSS (± 1kb)
Maintained ATACseq
G4s (HeLa BG4)
Maintained TOP2A
RPE1 H3K4me2
G4s (MDA-MB-231 BG4)
RPE1 H3K4me1
Typical enhancers
RPE1 H3K9ac
RPE1 H3K27ac
Maintained RAD21
Gained TOP2A
RPE1 H3K4me3
R-loops (HEK293 RNH-FLAG)
R-loops (HEK293 MapR)
G4s (K562 BG4)
G4s (HEK293T BG4)
Promoter
R-loops (HEK293 MapR, RNaseH-sen. excluded)
Maintained CTCF
G4s (SW1271 BG4)
Lost H3K27me3
R-loops (siSMARCA4 K562 DRIPc-seq)
Maintained H3K27me3
Gained CTCF
R-loops (siControl K562 DRIPc-seq)
R-loops (K562 DRIP-seq)
Mirror repeats
RPE1 H3K36me1
R-loops (NT2 DRIPc-seq)
COSMIC Breakpoints
R-loops (NT2 DRIP-seq, RNaseH-sen. excluded)
Gained H3K27m3
R-loops (NT2 DRIP-seq)
Z-DNA motifs
RPE1 H3K36me2
G4s (PQS)
R-loops (NT2 DRIP-seq, RNaseA-sen. excluded)
Inverted repeats
Replication initiation sites (RPE1 DNAscent)
G4s (Quadron)
Short tandem repeats
LADs (RPE1 LMNB1)
Non-DEG TSS (± 1kb)
Super enhancers
Replication termination sites (RPE1 DNAscent)
RPE1 H3K36me3
Direct repeats
Gained RAD21
RPE1 H3K27me3
A-phased repeat
R-loops (HEK293 RChIP)
R-loops (K562 RChIP)
Upregulated TSS (± 1kb)
RPE1 H3K9me3
Gained ATACseq

**Supplementary Fig. 7: Nucleosome occupancy changes where CTCF binding is altered after ARID1A loss.** **a** Heatmap showing the mean CTCF CUT&RUN signal for RPE1 parental (green), ARID1A KO (blue) and parental IgG control (grey) at combined parental and ARID1A KO CTCF consensus peaks. Average signal within each cluster is shown on top. **b** – **e** Venn diagrams showing the overlap between TOP2A or CTCF consensus peaks, matched for the genotype for parental (b) and ARID1A KO (c) mapped peaks, as well as overlap of CTCF peaks with shuffled parental TOP2A (d) or shuffled ARID1A KO TOP2A peaks (e). **f** – **k** Volcano plots showing delta mean and -log10 of false discovery rate (-log10(*FDR*)) of nucleosome occupancy in ARID1A KO versus parental RPE1 cells within +/- 500 bp from CTCF peaks that were lost (f), gained (g) or maintained (h) after ARID1A loss, and the at the respective shuffled peaks (i – k). Significantly altered sites (delta mean $< -0.05$ or $> 0.05$, p-value $< 0.1$) are coloured in blue for lower and red for higher nucleosome occupancy, with number of sites shown on top. **l** Bar chart showing the shuffle-background normalised delta mean ([KO mean – shuffled KO mean] – [Par mean – shuffled Par mean]) of nucleosome occupancy at different genomic locations. The features studied in more detail are highlighted in bold. Feature peaks were expanded 10 bp on both sides before intersecting with the bins and the mean of 200 permutations of shuffled peaks was used as the background for each feature.
